# Competing scaffold proteins direct the shared kinase GSK3 to alternative developmental signaling outputs

**DOI:** 10.64898/2026.12.18.775365

**Authors:** Noel Jameson, Maire Gavagan, Hayden R. Henry, Maximilian M.L. Neeley, Daniel S. Brush, Ju-Fen Zhu, Sasha Y. Zhang, Benjamin R. Myers, Dustin J. Maly, Shao-En Ong, Jennifer H. Kong, Miklos Guttman, Jesse G. Zalatan

## Abstract

GSK3 is a kinase shared by multiple signaling pathways in cell growth and differentiation, and the Axin scaffold protein specifies GSK3 for Wnt signaling. In principle, other scaffold proteins could direct GSK3 to alternative signaling outcomes, but direct evidence is limited. Here we identify multiple candidate GSK3 scaffold proteins and dissect the mechanism for scaffold-mediated regulation of GSK3 activity. First, we used HDX-MS to identify conformational changes in GSK3 that propagate from the distal Axin binding site to the kinase active site, providing a structural model to explain how Axin allosterically regulates GSK3 to specify activity for Wnt pathway substrates. Next, we used TurboID proximity labeling to identify candidate GSK3 scaffold proteins that compete for the Axin binding site. One of the top hits, SUFU, is a known regulator of GSK3 in the Hedgehog (Hh) signaling pathway, highlighting previously unrecognized convergent features of Wnt and Hh signaling. We demonstrate that Axin and SUFU compete for the same binding interface on GSK3 *in vitro* and in cells, which predicts that excess scaffold expression could disrupt alternative pathways by sequestering GSK3. However, this effect was not observed with either Wnt or Hh pathway reporters, suggesting that additional mechanisms operate in cells to prevent crosstalk from excess scaffold levels.

## Introduction

The kinase GSK3 is used in multiple signaling pathways to control distinct functions including cellular differentiation, tissue development, energy homeostasis, neuron physiology, and many others (*1*, *2*). To prevent inappropriate crosstalk between pathways, subpopulations of GSK3 can be specified for distinct functions utilizing a variety of mechanisms involving phosphoregulatory sites, subcellular localization, and scaffold proteins (*3*). These models have been developed largely through extensive research on well-studied systems like the Wnt pathway, and it is unclear if or how these mechanisms are relevant to other GSK3-dependent pathways.

In the Wnt pathway, GSK3 phosphorylates the transcriptional coactivator β-catenin, which regulates many downstream genes involved in cell growth and development (*4–6*). In the absence of Wnt ligand, constitutively active GSK3 phosphorylates β-catenin, which in turn triggers protein degradation to keep cellular β-catenin levels low (Figure 1A). This reaction is mediated by the scaffold protein Axin, which binds both GSK3 and β-catenin, forming the core components of a multi-protein “destruction complex” that also includes the upstream kinase CK1 and the APC scaffold protein (*7*, *8*). Together, these proteins mediate β-catenin phosphorylation and subsequent degradation. Stimulation of cells with a Wnt signal leads to inhibition of GSK3 within the destruction complex, resulting in a buildup of β-catenin and activation of downstream Wnt pathway gene expression (*9*, *10*).

**Figure 1.**
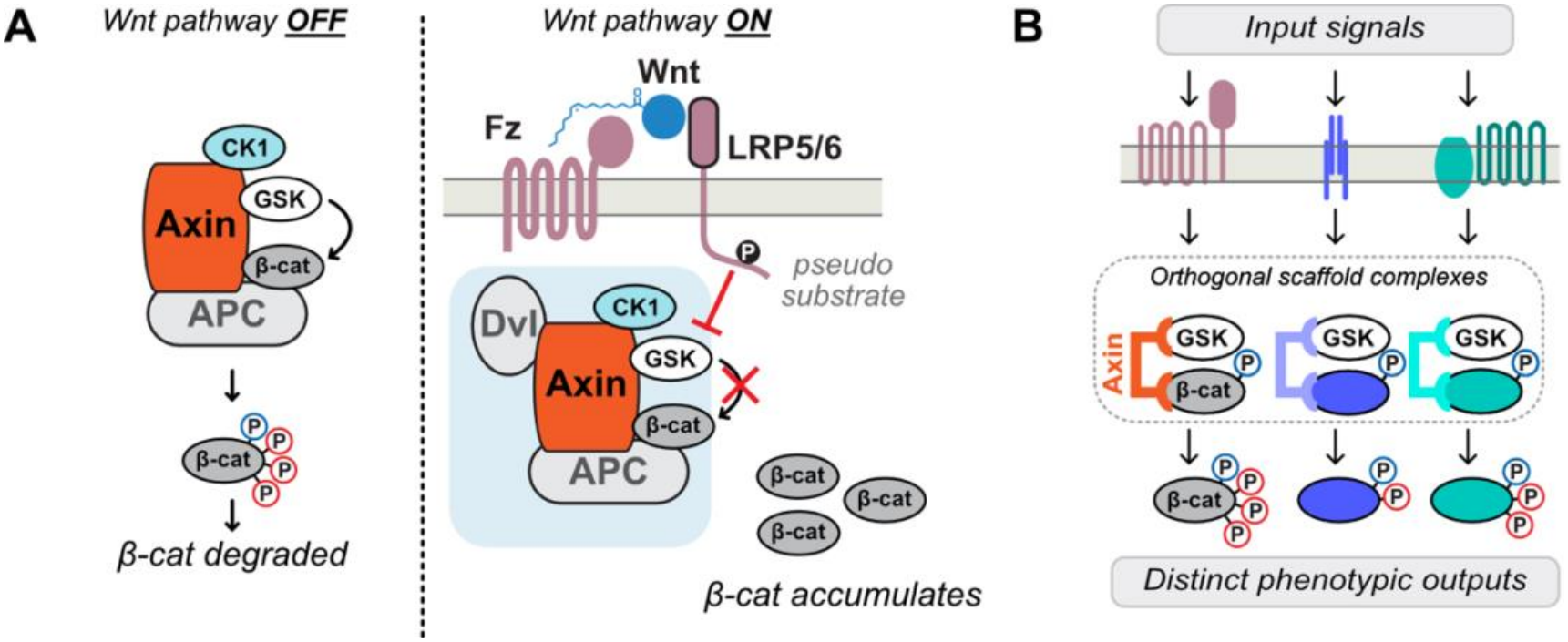
Axin promotes specificity in the Wnt signaling pathway. (A) Simplified schematic of the Wnt signaling pathway in the *off* and *on* state. GSK3 is a core component of the multiprotein destruction complex, which mediates phosphorylation of β-catenin, which is then degraded. Wnt signals inhibit phosphorylation, allowing cellular β-catenin levels to rise and activate downstream signaling. (B) Orthogonal signaling inputs for GSK3-dependent pathways could be mediated by orthogonal scaffold complexes, specifying distinct subpopulations of cellular GSK3 towards distinct signaling fates. GSK3 scaffold complexes could mediate single or multi-site phosphorylation of different substrates.

Two key mechanistic features enable Wnt signals to regulate only a Wnt-specific subpopulation of GSK3. First, the Axin scaffold protein accelerates the GSK3 reaction with β-catenin by suppressing competing reactions with non-Wnt substrates (*11–13*). Second, Wnt signals recruit the destruction complex to the membrane, bringing GSK3 into close proximity to a pseudosubstrate motif on the LRP5/6 coreceptor that inhibits kinase activity (*14*, *15*). Together, these mechanisms ensure that GSK3 phosphorylation of β-catenin only occurs in the destruction complex, and that inhibiting this subpopulation of GSK3 activates a Wnt response without inappropriately regulating other GSK3-dependent pathways (Figure 1A). Axin is typically present at substantially lower levels than GSK3 (*16*, *17*), which ensures that a substantial GSK3 pool is unaffected by Wnt-dependent regulation of the destruction complex.

GSK3 regulation has also been well-studied in insulin signaling, where in the absence of insulin GSK3 phosphorylates and inhibits glycogen synthase. Upon insulin stimulation, the upstream kinase Akt/PKB phosphorylates GSK3 at the N-terminal residue Ser9, which inhibits GSK3 by binding the active site and blocking substrate binding (*18*, *19*). Although insulin stimulation could in principle inhibit GSK3 globally, multiple mechanisms ensure that Wnt-associated GSK3 is not phosphorylated at Ser9 (*20–22*). The Axin scaffold protects GSK3 from upstream kinases that phosphorylate Ser9, and the destruction complex recruits phosphatases that promote Ser9 dephosphorylation (*23*, *24*). These mechanisms ensure that insulin signals do not inappropriately activate a Wnt response.

While we have plausible models for how Wnt and insulin signals are insulated from each other, GSK3 is also used in many other signaling pathways and the mechanisms for independent regulation are not fully understood (*1*). One possibility is that alternative scaffold proteins could specify Wnt-independent subpopulations of GSK3 by directly competing with Axin (Figure 1B). Further, these subpopulations could be insulated from insulin signaling if the alternative scaffolds promote pathway-specific kinase reactions and prevent improper activation by upstream kinases like Akt/PKB. Several alternative GSK3 scaffold proteins have been identified (*2*, *25*). Further, there are putative scaffold proteins that compete with Axin for GSK3, but these proteins do not have clear connections to other GSK3-dependent pathways (*26–28*). Thus, a potential role for alternative GSK3 scaffolds in signaling pathway insulation remains speculative.

To explore the functions of scaffold proteins in GSK3 regulation, we first systematically mapped how Axin interactions affect GSK3 structure, which resolves critical outstanding questions about how scaffold binding allosterically regulates GSK3 specificity. To identify alternative scaffold proteins that could use similar mechanisms to direct GSK3 to alternative outputs, we performed TurboID proximity labeling. One of the top hits, SUFU, is a known regulator of GSK3 in Hedgehog (Hh) signaling but its potential mechanistic similarities to Axin were previously unrecognized (*29*, *30*). The existence of an Axin-like scaffold in Hh signaling provides new insight into how GSK3 can be specified for independent functions in multiple signaling pathways that are central for development and homeostasis.

## Results

As a first step to understanding how Axin and other potential GSK3 scaffolds coordinate GSK3-dependent pathways, we sought to resolve key outstanding questions about how Axin regulates GSK3. We have a well-established biochemical model for Wnt signaling in which Axin allosterically perturbs the GSK3 active site to disrupt substrate binding. Recruitment of β-catenin to the scaffold complex specifically rescues the β-catenin phosphorylation reaction, while reactions with competing, non-Wnt substrates remain suppressed (*13*). However, although there are multiple x-ray crystal structures of GSK3 in the presence and absence of Axin (*15*, *31–33*), there are no Axin-induced perturbations to GSK3 structure that would explain the observed effects on GSK3 activity. Different crystal packing around the GSK3 active site further complicates comparisons between structures with and without Axin, and it remains unclear how Axin binding to a distal site on GSK3 results in perturbations to active site structure and function. We used the GSK3β isoform for all biochemical experiments described below; GSK3α and GSK3β are functionally redundant in Wnt signaling (*34*), although there are isoform-specific differences in other pathways (*21*, *35*).

### The GSK3 binding domain fragment of Axin is sufficient to allosterically modify the GSK3 active site

Because Axin is a large protein with many potential interactions, we first identified a minimal fragment of Axin suitable for structural characterization. In prior work, we showed that both full-length Axin (Axin_FL) and a minimal Axin scaffold perturb GSK3 substrate binding while rescuing the β-catenin reaction (*13*). The minimal Axin scaffold contained only the GSK3 and β-catenin binding domains (Axin residues 384-518), and additional domain mapping experiments with full-length Axin suggested that the GSK3 binding domain (GBD) is responsible for allosterically disrupting binding to all substrates while the β-catenin binding domain (BCD) acts as a tether to rescue β-catenin binding (*13*). To determine if the free Axin_GBD (Axin_381-407_) is sufficient to allosterically disrupt GSK3 substrate binding, we purified this fragment for kinetic studies. This fragment contains the minimal motif that directly binds to GSK3 in x-ray crystal structures (Axin_383-401_ in PDB 1O9U and Axin_383-402_ in PDB 4NM0) (*15*, *32*), plus a few additional flanking residues that may contribute to folding and function (*33*, *36*). The Axin_GBD binds to a site on GSK3 that is distal to the active site, and structural modeling suggests that it is too far to have a steric effect on substrate binding in the active site (*24*).

We used a biochemically reconstituted system to assess if the Axin_GBD has the same kinetic effects on GSK3 reactions as the larger Axin fragments (i.e. a *K*_M_ increase). We measured GSK3 reaction rates with phosphoprimed β-catenin (pS45-β-catenin) in the presence or absence of saturating concentrations of Axin_GBD, and determined the steady-state kinetic parameters *k*_cat_ (the catalytic constant), *K*_M_ (the Michaelis constant), and *k*_cat_/*K*_M_ (the apparent second-order rate constant), as described previously (*13*, *24*, *33*). In the presence of Axin_GBD, *k*_cat_/*K*_M_ decreases 19-fold (Figure 2A, Table 1). Because the reaction did not saturate, we can only place a limit that *K*_M_ increases by a factor of ≥6-fold. These effects are similar to the effects observed with AxinΔBCD, a full length protein with the BCD removed (*13*), and suggest that the Axin_GBD is sufficient to perturb the GSK3 active site and disrupt substrate binding. Axin_GBD was therefore used for subsequent structural characterization.

**Figure 2.**
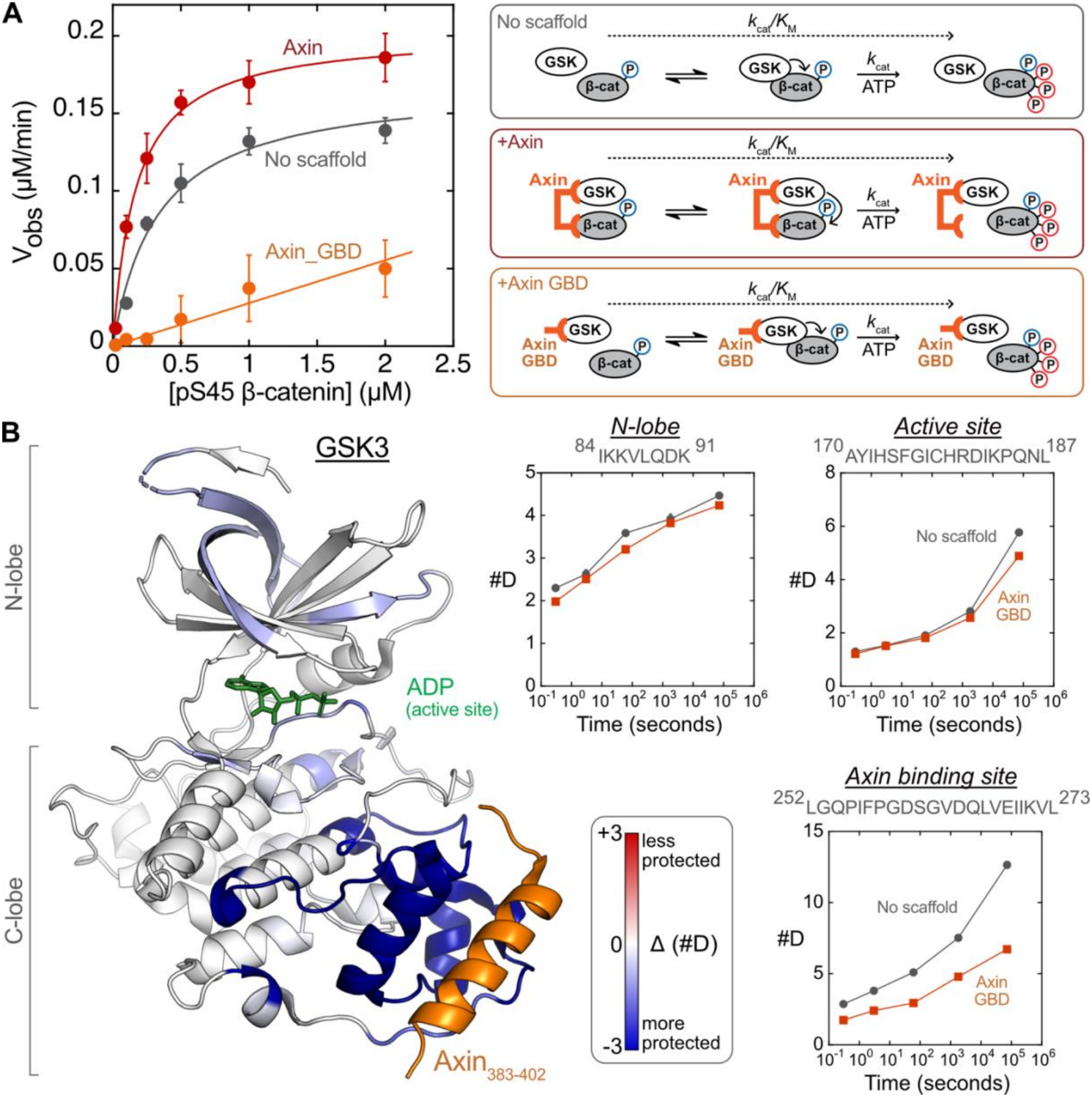
Axin binding perturbs the GSK3 active site. (A) Michaelis-Menten plot of V_obs_ vs [pS45 β -catenin] at 10 nM GSK3β in the presence of 500 nM Axin_FL or 3 µM Axin_GBD. Axin concentrations were >10-fold above their respective *K*_d_ values (Table S1). Data for Axin_FL and no scaffold reactions are reproduced from previous work (*13*). There was no clear evidence of saturation for the Axin_GBD reaction; these data were fit to a linear model (see Methods). Values are means ± SD for N = 3 independent replicates. (B) Structure of GSK3β in complex with Axin_383-402_ (PDB 4NM0), annotated with regions that have a statistically significant difference in deuterium uptake upon Axin_GBD binding (see Methods). Coloring from blue to white to red indicates increased protection (blue), no apparent change (white), and decreased protection (red) from deuterium uptake summed across all five timepoints. Representative deuterium uptake vs. time plots are shown for three key regions. Values are means ± SD for N = 4 independent deuterated samples per condition, and most error bars are too small to see at this scale. See Figure S3 for a complete list of significant peptides, with overlapping and adjacent peptides in each region. Complete HDX-MS data for all peptides along with the statistical summary of the dataset are included in Supplemental file S2.

**Table 1.** Kinetic parameters for GSK3 reactions.^a^.

| **Substrate** | **Reaction** | *k*<sub>cat</sub> (s<sup>-1</sup>) | *K*<sub>M</sub> (µM) | *k*<sub>cat</sub>/*K*<sub>M</sub> (M<sup>-1</sup>s<sup>-1</sup>) |
|---|---|---|---|---|
| pS45–β-catenin | WT GSK3β (no scaffold)<sup>b</sup> | (2.8 ± 0.1) × 10<sup>-1</sup> | 0.33 ± 0.05 | (8.5 ± 1.0) × 10<sup>5</sup> |
| (primed) | WT GSK3β +Axin<sup>b</sup> | (3.4 ± 0.1) × 10<sup>-1</sup> | 0.17 ± 0.02 | (2.0 ± 0.2) × 10<sup>6</sup> |
|  | WT GSK3β +Axin_GBD | n.d | n.d. (≥2 µM) | (4.4 ± 0.6) × 10<sup>4</sup> |
|  | WT GSK3β +SUFU_GBD | n.d. | n.d. (≥1 µM) | (1.3 ± 0.2) × 10<sup>5</sup> |
| pS45–β-catenin | GSK3β F67A (no scaffold) | (1.4 ± 0.1) × 10<sup>-3</sup> | 0.03 ± 0.009 | (2.8 ± 1.0) × 10<sup>4</sup> |
| (primed) | GSK3β F67A +Axin_GBD | (2.2 ± 0.1) × 10<sup>-4</sup> | 0.07 ± 0.04 | (3.0 ± 1.0) × 10<sup>3</sup> |
| CREB<sub>127-135</sub> | WT GSK3β (no scaffold) | n.d. | n.d. (≥500 nM) | (2.2 ± 0.5) × 10<sup>1</sup> |
| (unprimed) | WT GSK3β +Axin_GBD | n.d. | n.d. (≥500 nM) | (2.5 ± 0.3) × 10<sup>0</sup> |

<sup>a</sup>Kinetic parameters were obtained from fitting kinetic models to the initial rate data (Figures 2, 5, S5, & S6). Reactions labeled “+Axin” were performed with full-length Axin. Reactions labeled “+Axin\_GBD” were performed with a peptide containing the Axin GSK3 binding domain (Axin 381-407). Reactions labeled “+SUFU\_GBD” were performed with a minimal peptide containing the SUFU GSK3 binding domain (SUFU 281-340). Standard errors are from nonlinear, least squares fits to the initial rate data. Several reactions did not detectably saturate and only values of *k*<sub>cat</sub>/*K*<sub>M</sub> could be accurately determined (see Methods). For these reactions, *k*<sub>cat</sub> and *K*<sub>M</sub> are reported as n.d. (not detectable) with a limit for *K*<sub>M</sub> at the highest measured substrate concentration. For the SUFU\_GBD reaction, we placed a conservative *K*<sub>M</sub> limit of ≥1 µM because the observed rate at 2 µM deviates modestly from a linear fit.
<sup>b</sup>Data for the reactions of pS45–β-catenin with WT GSK3β and pS9-GSK3β (±Axin) were reported previously (*24*).

### Hydrogen-deuterium exchange reveals an Axin-mediated long-range allosteric network in GSK3

We previously found that small perturbations to GSK3, not resolved in x-ray crystal structures, can have large effects on catalysis (*33*), affecting both the kinase active site (*13*) and the accessibility of the regulatory site Ser9 (*24*). We therefore turned to an alternative structural characterization method, hydrogen-deuterium exchange mass spectrometry (HDX-MS), to determine how Axin binding affects GSK3 structure. This approach can capture transient states and subtle structural perturbations in solution (*37*, *38*). We prepared the GSK3•Axin_GBD complex using 1:1 GSK3:Axin_GBD concentrations ∼3-fold above the measured *K*_d_ (Figure S1). We avoided higher GSK3 concentrations which could induce homodimerization (*39*) (see Methods). Both free GSK3 and GSK3•Axin_GBD were subjected to deuterium exchange and quenched at multiple timepoints. Protease digestion with nepenthesin II provided a final set of 284 peptides with sufficient signal to monitor deuterium exchange, corresponding to 94.4% sequence coverage of GSK3. The GSK3 activation loop residue Tyr216 was predominantly phosphorylated (Methods & Figure S2), as expected based on previous biochemical and structural characterization (*13*, *15*, *24*, *32*), and only phospho-Tyr216 peptides were included in subsequent analysis.

We identified three regions of GSK3 with statistically significant decreases in deuterium uptake due to Axin binding (Figure 2B, S3 & Supplemental file S2). As expected, one group of peptides mapped to the Axin binding surface of GSK3, consistent with direct protection due to the binding interaction. Another group of peptides mapped to the active site of GSK3, including the general base Asp181, the ATP-coordinating residue Lys183, the Mg^2+^-binding residue N186, the activation loop residue phospho-Tyr216, and Arg180 which forms part of the pocket that binds the phosphoprimed residue of GSK3 substrates (*31*). A third group of peptides mapped to the N-terminal lobe of GSK3, including the ATP binding loop that connects the N- and C-lobes. In all cases, multiple overlapping or adjacent peptides were detected with significant changes in deuterium uptake (Figure S3). Taken together, these results indicate that Axin binding produces a long-range network of structural perturbations that allosterically links the Axin binding domain to the kinase active site and the N-terminal lobe of GSK3. These perturbations were not evident in available crystal structures, and HDX provides the first direct structural evidence that Axin perturbs the GSK3 active site to allosterically modulate substrate binding (*13*). The observed perturbations to the N-terminal lobe are also consistent with biochemical data suggesting that Axin regulates the accessibility of the N-terminal regulatory site Ser9 (*24*). However, both the HDX-MS data (Supplemental File S2) and previous crystal structures (*15*, *31*, *32*) suggest that Ser9 itself is located in a flexible peptide in the presence or absence of Axin, and it remains to be determined exactly how Axin affects Ser9 accessibility.

### Axin-mediated allosteric regulation perturbs the glycine-rich substrate binding loop

Although the HDX data demonstrates an allosteric connection from Axin binding to the GSK3 active site, it does not provide high resolution information on which active site interactions are affected. We considered multiple structural motifs in or near the GSK3 active site that could be perturbed by Axin and potentially affect binding to protein substrates. We prioritized motifs that have been implicated in regulation of other kinases (*15*, *33*, *40*), and that are contained in peptides that show changes in deuterium uptake between free GSK3 and GSK3•Axin_GBD. We did not observe an effect on the *K*_M_ for ATP from Axin_GBD (Figure S4) or full length Axin (*13*), and we observed a relatively small effect on the binding site for the phosphoprimed residue on the substrate (i.e. the priming pocket) (Figure S5). We also considered the glycine-rich loop, which did not itself show changes in deuterium uptake but is structurally adjacent to peptides that show changes (Figure S3). For mutations in this loop, we observed kinetic effects suggesting that it is directly affected by Axin binding (Figure S6). This loop assists with substrate binding by packing Phe67 of GSK3 against the P+2 substrate residue (*33*). By closing the glycine-rich loop, Phe67 promotes a catalytically competent conformation (*15*), and mutation of Phe67 has large detrimental effects on catalytic activity (*41*) (Figure S6 & Table 1). To evaluate if Phe67 is perturbed upon Axin binding, we compared β-catenin phosphorylation kinetics for wild type and F67A GSK3 in the presence and absence of Axin. For F67A GSK3, Axin increases *K*_M_ by ∼2-fold, significantly smaller than the ≥6-fold effect observed with wild type GSK3 (Figure S6). Taken together, the HDX data (Figure 2B) and the kinetic data (Figure S6) suggest that Axin-mediated perturbation of the active site disrupts interactions between GSK3 and protein substrates, and the glycine-rich loop could be a major contributor. However, we do not have direct structural evidence for perturbations to the glycine-rich loop, and alternative structural methods may be needed to directly test this model. We note that HDX-MS data for peptides in this region indicated a high degree of deuteration by the earliest timepoint, suggesting that the conventional timepoints used here are not sufficient to completely measure all perturbations elicited by Axin. Finally, multiple other GSK3 active site residues are included in peptides that show significant changes in deuterium uptake (Figure S3), and small structural perturbations across the active site could contribute to the large effects of Axin binding on GSK3 activity (*13*).

### Proximity labeling enables the detection of candidate GSK3 scaffolds

The Axin scaffold specifies GSK3 for signaling in the Wnt pathway by tethering β-catenin and suppressing reactions with competing, non-Wnt substrates. Our prior biochemical work (*13*, *24*, *33*) and current structural analysis provide a plausible molecular mechanism to explain this behavior, with Axin allosterically tuning the GSK3 active site to disrupt substrate binding. Because GSK3 is used by many distinct signaling pathways (*1*), we hypothesized that other scaffold proteins could bind GSK3 at the same interface as Axin and use similar mechanisms to specify GSK3 for different signaling functions. Competition between scaffolds would then define Wnt-independent subpopulations of cellular GSK3 that would allow cells to use a shared kinase resource for distinct functions. Therefore, we sought to identify candidate scaffold proteins that bind GSK3 at the same interface as Axin and have known functions in other signaling networks.

To identify putative GSK3 scaffolds, we utilized the proximity labeling tool Turbo-ID (*42*, *43*) in HEK293T cells. When fused to a target protein, the TurboID ligase biotinylates proteins within a 9-10 nm radius (*43*, *44*). Enrichment and detection of biotinylated proteins enable the identification of the target protein interactome. To find proteins that specifically compete with Axin, we compared the interactomes of free GSK3 and GSK3•Axin_GBD (Figure 3A). We used a direct GSK3-Axin_GBD fusion to ensure that the Axin binding site on GSK3 was fully occupied and unlikely to be displaced by endogenous protein competitors in trans. We introduced a peptide linker between GSK3 and Axin_GBD and confirmed that it was compatible with the known binding interaction using an AlphaFold3 model (Figure S7). Using HEK293T cells stably expressing TurboID fusions of either GSK3 or GSK3-Axin_GBD, we treated cells with biotin and quantified biotinylated proteins with label-free quantitative mass spectroscopy following lysis and streptavidin enrichment. We identified 179 proteins that were under-enriched (log_2_(fold-change) < -0.5, -log_10_(p-value) ≥ 2) in the GSK3-Axin_GBD interactome relative to free GSK3 (Figure 3B, Supplemental file S3). As expected, one of the top hits was FRAT, a known GSK3 binder that competes with Axin (*28*, *39*). However, many of the hits are likely to be indirect binders, because displacing scaffolds will also displace any proteins bound to these scaffolds. Axin itself binds to many signaling proteins (*45*), and other GSK3 scaffolds could have similarly large interactomes. We also observed proteins that were over-enriched in the GSK3-Axin_GBD interactome relative to free GSK3 (Figure 3B), possibly reflecting unique interactions of GSK3 when not bound to endogenous Axin or Axin competitors. GO term analysis suggests a connection to RNA splicing (Supplemental file S4), and these hits were not analyzed further. Finally, Axin itself was identified as over-enriched (Supplemental file S3); however this hit is a false positive due to detection of Axin_GBD peptides that are part of the TurboID_GSK3-Axin_GBD construct (Figure S8). The Axin homolog Axin2 was slightly under-enriched, although the observed effect was below the significance threshold (Supplemental file S3).

**Figure 3.**
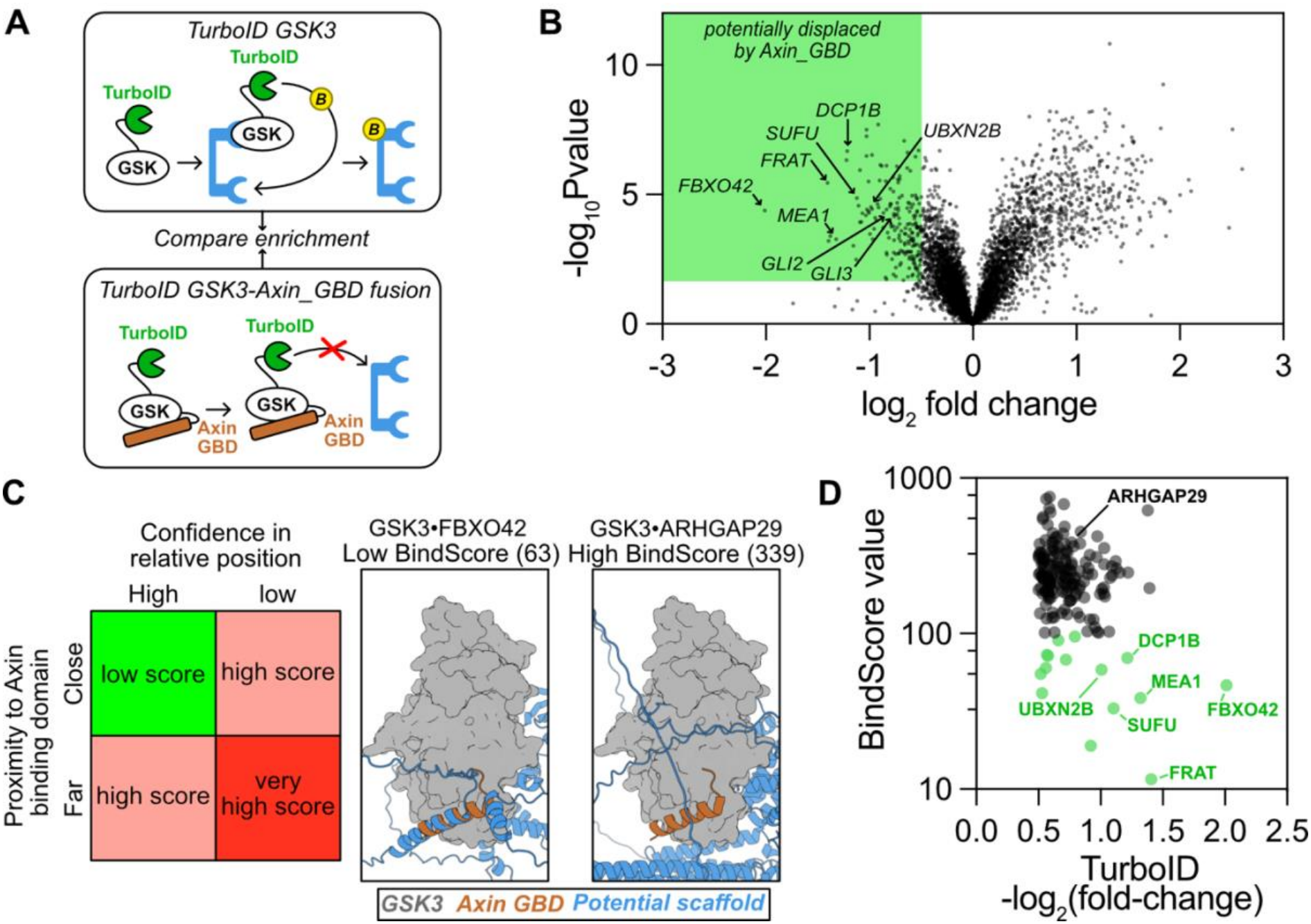
TurboID proximity labeling identifies GSK3β binding proteins that compete with Axin. (A) Schematic for the TurboID proximity labeling experiment. Proteins that compete with Axin for GSK3β can be found by comparing TurboID enrichment between GSK3 and GSK3-Axin_GBD. (B) Volcano plot of -log_10_(P-value) vs log_2_(fold-change). Gray circles correspond to individual proteins, and darker coloring indicates multiple superimposed symbols. The green region highlights proteins that are underenriched in the GSK3-Axin_GBD fusion and potentially displaced by Axin (log_2_(fold-change) < -0.5, -log_10_(p-value) ≥ 2). Blue circles indicate proteins of interest for further analysis. Fold-change values are from N = 5 independent TurboID samples for each group (GSK3 and GSK3-Axin_GBD). Raw data are provided in Supplemental file S3; processed data used for the volcano plot are in Supplemental file S1. (C) BindScore reports on the proximity between a target protein and the Axin binding domain of GSK3β, as well as the confidence of the binding interaction (see methods and Figure S9). Predicted structures of representative TurboID hits with low BindScores (FBXO42) and high BindScores (ARHGAP29) are aligned against the GSK3• Axin_383-402_ complex (PDB 4NM0). (D) Plot of BindScore values vs -log_2_(fold-change) from TurboID analysis. BindScore values are means from N = 5 independent calculations. Fifteen proteins with the lowest BindScores are highlighted in green.

To identify direct, Axin-competitive binders of GSK3 from the under-enriched TurboID hits, we used a structure modeling approach. We used AlphaFold3 to predict the structures of all 179 under-enriched proteins in complex with GSK3. We then used a scoring metric (BindScore, Figure S9A) to rank the confidence that the target proteins occupy the Axin binding site on GSK3. BindScore values were calculated based on the confidence of the predicted binding interface structure (i.e. PAE values) and the proximity of the target protein to GSK3 residues at the Axin binding surface, with a low BindScore corresponding to a high ranking (Figure 3C). This metric eliminates low confidence predictions and proteins that may bind to other surfaces on GSK3. The 10 proteins with the lowest BindScores include FRAT, a known GSK3 binder, and five proteins with previously-identified roles in GSK3-dependent signaling pathways (Figure 3D) (*29*, *35*, *39*, *46–48*). These five proteins were recombinantly expressed and purified for further analysis. To validate that these proteins directly bind to GSK3, we performed GST pulldown assays with purified proteins. Of the five candidate proteins, four exhibited significant binding to GSK3 relative to the GST negative control, confirming that they are direct GSK3 binders (Figure 4 and S10). These four proteins include DCP1b, an mRNA decapping enzyme (*35*); FBXO42, a component of the SCF complex responsible for recognizing and ubiquitinating p53 (*46*, *49*); UBXN2B, a cytoskeletal component involved in mitotic spindle progression (*48*); and SUFU, a regulatory scaffold in the Hedgehog (Hh) signaling pathway (*29*). GSK3 has been implicated in p53 degradation and cytoskeletal function (*46*, *48*), but no direct interactions with FBXO42 or UBXN2B have been reported previously. DCP1b was captured in a GSK3 proximity labeling experiment as a potential direct or indirect interactor (*35*), and our data suggest that this interaction is direct. For SUFU, pulldown experiments have previously suggested a role as a GSK3 scaffold for Gli3 phosphorylation in Hh signaling (*29*).

**Figure 4.**
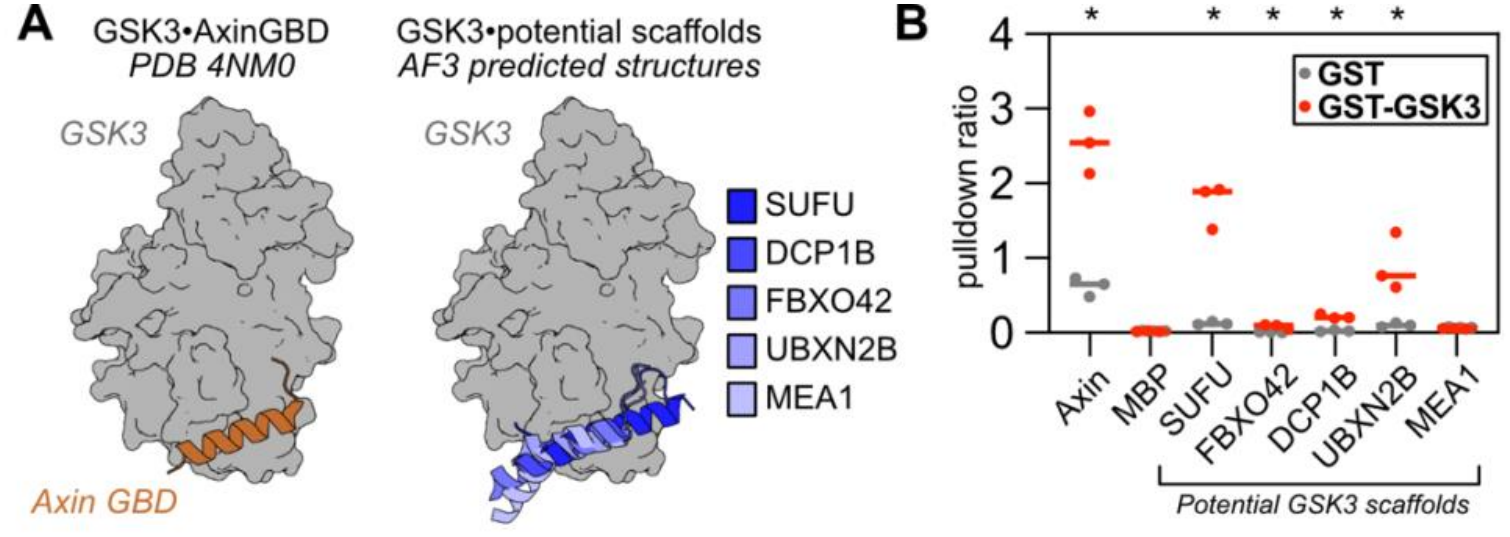
Candidate scaffold proteins bind GSK3β. (A) Structure of the GSK3β•Axin_383-402_ complex (PDB 4NM0) and comparison to AlphaFold3 structural predictions of five high-confidence binding proteins. Structural models of high-confidence binding proteins were truncated to only display the predicted GSK3 binding domains. (B) Quantitative *in vitro* pulldowns to GST-GSK3β with known interactors (Axin) and predicted binding proteins (SUFU, FBXO42, DCP1B, UBXN2B, MEA1), along with non-binding negative control maltose binding protein (MBP). The amount of prey protein in each pulldown was normalized to the amount of bait protein to yield the pulldown ratio (see methods). Western blot source data are shown in Figure S10. Values are mean for N = 3 independent pulldown experiments across both groups (GST and GST-GSK3 baits). An asterisk indicates that the difference in pulldown ratio between GST and GST-GSK is statistically significant (unpaired t-test, N = 3, Axin p-value: 0.002, SUFU p-value: <0.001, FBXO42 p-value: 0.009, DCP1B p-value: <0.001, UBXN2B p-value: 0.023).

For all four biochemically-validated hits with functional similarity to Axin, none were detected in a BLAST search against human Axin within an E-value cutoff of 0.05 (*50*). However, structural alignments of the minimal GSK3 binding domains identified sequence homology between Axin and three hits: FBXO42, DCP1b, and UBXN2B (Figure 4A and Figure S9B). In contrast, SUFU is predicted to bind in the opposite orientation, although it positions similar hydrophobic amino acids for direct contacts with GSK3 (Figure S9B). Taken together, there is no evidence that these proteins diverged from a common ancestor and a clear indication of convergent evolution for Axin and SUFU.

The functional similarity between Axin and SUFU has intriguing implications for potential interactions between Wnt and Hh signaling, and we therefore prioritized SUFU for further analysis. In the Hh signaling pathway, PKA phosphorylates Gli family transcription factors, which primes them for subsequent phosphorylation by GSK3 and subsequently leads to proteolytic truncation or degradation (*51–56*). Hh pathway activation inhibits PKA phosphorylation of Gli (*57*), which prevents the subsequent Gli processing steps. Thus, although GSK3 itself is not directly regulated by Hh signals (*52*, *57*), inhibition of PKA prevents GSK3 from acting on Gli. However, many other signaling pathways directly inhibit GSK3 activity (*1–3*), so GSK3 associated with the Hh pathway likely needs to be insulated from other GSK3-regulating signals. Because SUFU is the putative scaffold that links GSK3 with Gli family proteins (*29*, *58*), it could define a Wnt-independent subpopulation of GSK3 that is specified for the Hh pathway. Consistent with this possibility, the Hh pathway GSK3 substrates Gli2 and Gli3 were both under-enriched in the GSK3-Axin_GBD TurboID interactome relative to free GSK3 (Figure 3B), likely due to the direct displacement of SUFU by Axin. This similarity between Axin and SUFU has not been previously recognized, presumably because it was not known that SUFU and Axin target the same interface on GSK3.

### SUFU allosterically regulates GSK3

In the Wnt pathway, Axin promotes specificity by tethering β-catenin while suppressing reactions with other substrates. The suppression effect is mediated by the Axin_GBD (Figure 2A) while tethering is mediated by a separate binding domain (*13*). To determine if SUFU and Axin have similar biophysical effects on GSK3, we evaluated whether a minimal SUFU fragment suppresses GSK3 activity. Similar to Axin_GBD, the minimal SUFU fragment is unlikely to sterically block the GSK3 active site, and we expect any effects on GSK3 activity to be a consequence of allosteric perturbations of the active site (*24*).

We measured GSK3-catalyzed phosphorylation of pS45-β-catenin in the presence or absence of a minimal SUFU GSK3 binding domain peptide (SUFU_GBD, residues 281-340 based on the AlphaFold3 model; this region of SUFU is intrinsically disordered and unresolved in x-ray crystal structures (*59*, *60*)). SUFU_GBD binding to GSK3 decreases *k*_cat_/*K*_M_ by 7-fold relative to the free GSK3 reaction, similar to the 19-fold *k*_cat_/*K*_M_ decrease observed with Axin_GBD (Figure 5). The observed *K*_d_ for SUFU_GBD binding to GSK3 was 0.8 ± 0.3 µM (Figure S13), modestly weaker than the *K*_d_ of 0.3 ± 0.1 µM for Axin_GBD binding (Figure S1A). As observed with Axin_GBD, the interaction of SUFU_GBD with GSK3 produced an increase in the *K*_M_ for pS45-β-catenin by ≥3-fold (there is evidence for partial saturation at the highest substrate concentration, placing a limit of *K*_M_ ≥ 1 µM, Figure 5). Taken together, these results suggest that SUFU and Axin could use the same insulation mechanism to direct GSK3 activity by suppressing competing, non-scaffolded reactions and rescuing specific, scaffold-bound substrates. This mechanism can explain how Axin specifies GSK3 towards the Wnt-specific substrate β-catenin (*13*), while SUFU defines a distinct GSK3 subpopulation to promote the phosphorylation of Gli family transcription factors (*29*). Future work could directly test this model by biochemically reconstituting GSK3 reactions with Gli in the presence and absence of SUFU, similar to our previous work with Axin (*13*). Although Gli proteins may be largely disordered, recent work characterizing the SUFU•Gli interaction interface will facilitate biochemical studies (*61*).

**Figure 5.**
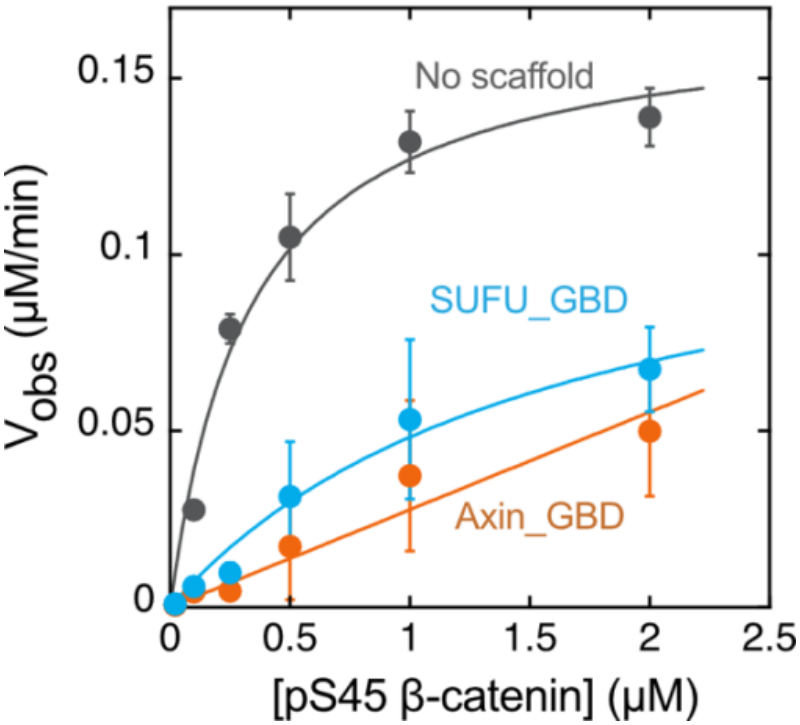
SUFU_GBD suppresses GSK3β activity. Michaelis-Menten plot of V_obs_ vs [pS45 β -catenin] at 10 nM GSK3β in the presence of 8 µM SUFU_GBD or 3 µM Axin_GBD. GBD concentrations were ∼10-fold above their respective *K*_d_ values (Table S1). Data for the no scaffold reaction is reproduced from previous work (*13*). Values are means ± SD for N = 3 independent replicates.

### SUFU and Axin compete for GSK3 in vitro and in cells

Because SUFU and Axin are predicted to interact with the same GSK3 binding interface (Figure 4A), we expected that GSK3 should be able to bind only one scaffold at a time. We tested this hypothesis in an *in vitro* pulldown assay using purified GST-GSK3 as bait and full length Axin and SUFU as competing prey proteins (Figure 6A). At a fixed Axin concentration, increasing the concentration of SUFU bait resulted in an increase in SUFU binding and a decrease in Axin binding (Figure 6B). This result confirms that Axin and SUFU compete for the same GSK3 binding interface.

**Figure 6.**
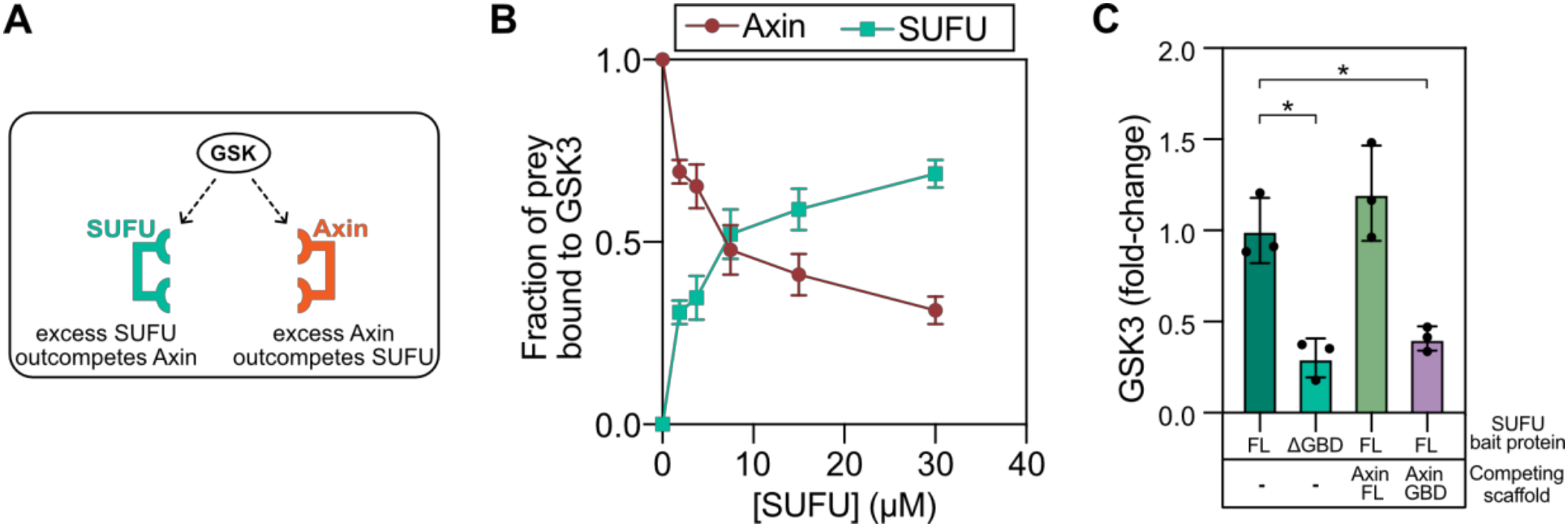
SUFU competes with Axin for GSK3β binding. (A) Schematic model of Axin and SUFU competition for GSK3. (B) Competitive *in vitro* pulldown with GST-GSK3 bait and competing prey proteins MBP_Axin or MBP_SUFU (both full length) as a function of increasing MBP_SUFU concentration. Pulldowns were conducted with 500 nM GST-GSK3 and 500 nM Axin in the presence of varied concentrations of SUFU in triplicate. Fraction of prey bound to GSK3 was calculated as: Fraction_Axin_ = Axin / (Axin + SUFU) and Fraction_SUFU_ = SUFU / (Axin + SUFU). Values are mean ± SD for N = 3 independent experiments. See Figure S11 for corresponding blot images and a negative control with free MBP. (C) Competitive pulldown in HEK293 cells for endogenous GSK3β (prey) with overexpressed FLAG-tagged SUFU (bait). Pulldowns were performed in the presence or absence of competing overexpressed Axin. The amount of GSK3β was normalized to the amount of SUFU bait, and fold-change values were calculated relative to the SUFU FL sample. Values are mean ± SD for N = 3 pulldown experiments across groups: SUFU, SUFUΔGBD, Axin_FL, Axin_GBD (one-way ANOVA, p-value: 0.0004. Dunnett’s post-hoc comparison against SUFU_FL pulldown, Adjusted p-values: SUFUΔGBD: 0.0026, Axin_FL: 0.3772, Axin_GBD: 0.007). See Figure S12 for corresponding blot images.

To determine if Axin and SUFU compete for a shared pool of GSK3 in cells, we performed competition pulldown experiments in HEK293T cells. We first confirmed that the minimal SUFU_GBD is necessary for GSK3 binding in cells. Consistent with prior work (*29*), we observed that full length SUFU pulls down endogenous cellular GSK3 and this interaction is abrogated with SUFUΔGBD (full length SUFU with residues 281-340 removed) (Figure 6C).

We proceeded to evaluate if Axin and SUFU compete in cells. To cells expressing full length, FLAG-tagged SUFU, we delivered plasmids overexpressing full length Axin or Axin_GBD. We observed that Axin_GBD caused nearly complete loss of GSK3 binding to SUFU (Figure 6C), comparable to GSK3 levels enriched with SUFUΔGBD. We did not observe a similar effect with full length Axin, which could be due to lower expression levels of Axin compared to Axin_GBD in this assay. Taken together, these results suggest that Axin_GBD can outcompete SUFU_GBD for a shared GSK3 pool.

### Axin overexpression does not activate Hh-dependent transcription

If Axin displaces GSK3 from SUFU in cells, we expect to observe a functional effect on downstream Hh signaling. In basal, unstimulated cells, SUFU promotes GSK3 phosphorylation of the transcription factor Gli3 (*29*), which leads to ubiquitination and partial proteolysis to the transcriptional repressor Gli3^R^ (*51–53*) (Figure 7A). If Axin displaces GSK3 from SUFU, GSK3 should be prevented from phosphorylating Gli3, leading to activation of Hh-dependent transcription. To evaluate this possibility, we transfected NIH/3T3 cells with Axin, the Axin_GBD, or an mCherry negative control together with a Gli transcriptional reporter (*62*). NIH/3T3 cells were used for this experiment because they are Hh-responsive, unlike HEK293 cells (*63*). As a positive control, we also transfected cells with the PKA inhibitor peptide PKIa(5–24), which should prevent conversion to Gli3^R^ by blocking the upstream PKA reaction with Gli3 (*64–66*). Consistent with prior results (*67–69*), we observed that PKI activated the Gli reporter (Figure 7B). The observed PKI effect was comparable to, although slightly less than, cells treated with Smoothened agonist (SAG), a small molecule Hh pathway activator (*70*). However, there was no detectable Gli reporter activation with Axin or Axin_GBD (Figure 7B).

**Figure 7.**
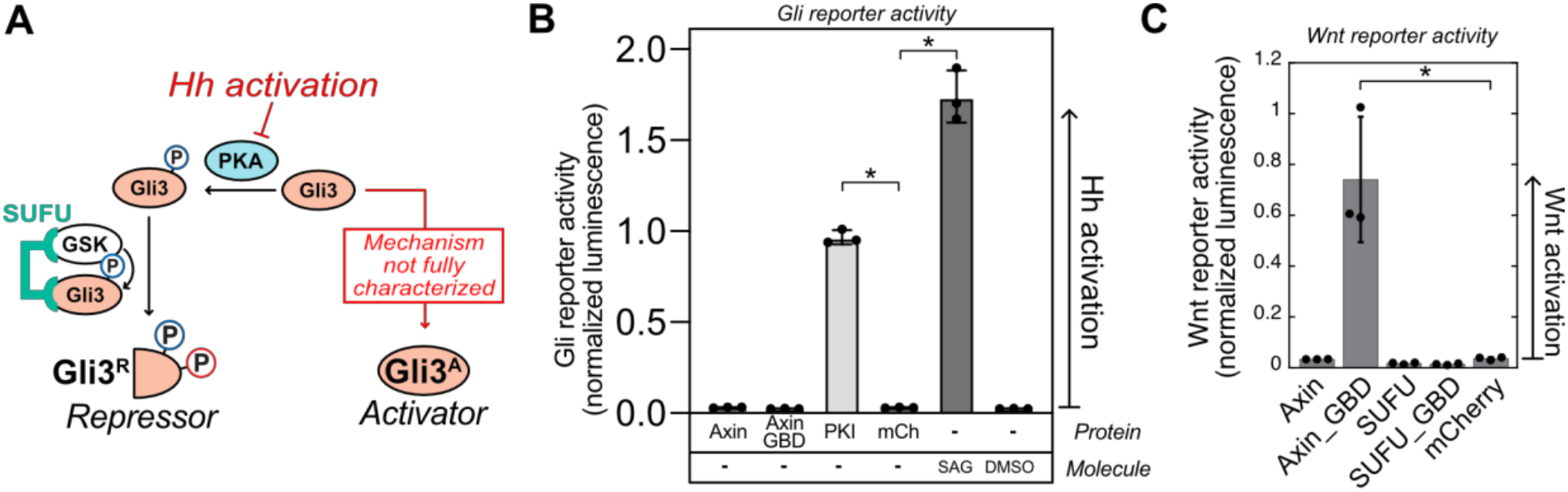
Effects of competing scaffold overexpression on GSK3 signaling in cells. (A) Schematic for PKA-dependent Gli3 phosphorylation regulated by Hh signaling. (B) Gli transcriptional reporter assay in NIH/3T3 cells. Cells were co-transfected with Gli nanoluciferase reporter and constitutive PGK-Firefly Luciferase as a transfection control. Cells were co-transfected with either Axin, Axin_GBD, PKI (positive control), or mCherry (negative control), or treated with 1 µM Smoothened Agonist (SAG21k). Values are mean ± SD for N = 3 independent experiments (one-way ANOVA, P-value < 0.0001. Dunnett’s post-hoc comparison against mCherry transfection group, adjusted P-values: Axin: >0.9999, Axin_GBD: >0.9999, PKI: <0.0001, SAG21k: <0.0001, DMSO: >0.9999). (C) Wnt transcriptional reporter assay in NIH/3T3 cells. Cells were co-transfected with a SuperTopFLASH nanoluciferase reporter and constitutive PGK-Firefly Luciferase as a transfection control. Cells were cotransfected with either Axin, Axin_GBD, SUFU, SUFU_GBD, or mCherry (negative control). Values are mean ± SD for N = 3 independent experiments (one-way ANOVA, P-value < 0.0001. Dunnett’s post-hoc comparison against mCherry transfection group, adjusted P-values: Axin: >0.9999, Axin_GBD: <0.0001, SUFU: >0.9999, SUFU_GBD: >0.9999).

The lack of Hh pathway activation from Axin overexpression is consistent with known features of Hh signaling, in which Gli3-dependent transcription is controlled both by loss of the Gli3^R^ transcriptional repressor and the conversion of full length Gli3 into the activator form Gli3^A^ (*53*, *69*, *71*). In the absence of a Hh signal, PKA-dependent Gli3 phosphopriming leads to GSK3-dependent processing to Gli3^R^ (Figure 7A) (*54*, *72*). In the presence of a Hh signal, PKA inhibition prevents the formation of Gli3^R^ (*73*), which allows conversion of Gli3 to the active, nuclear-localized Gli3^A^ form, possibly through additional kinase reactions (*53*, *69*, *71*). Thus, the multi-state nature of Hh signaling, involving both relief of Gli3^R^ inhibition and the presence of Gli3^A^ (*52*, *53*), may contribute to insulating the Hh pathway from GSK3 inhibition, which will block Gli3^R^ formation but is not expected to produce Gli3^A^.

### SUFU expression does not activate a Wnt pathway response

Previous results have established that Axin competitors can displace GSK3 from Axin, which activates a Wnt response by preventing the phosphorylation and degradation of β-catenin (*28*, *36*, *74–77*) (Figure 1A). We evaluated whether SUFU can displace GSK3 from Axin in both NIH/3T3 and HEK293 cells. Consistent with previous reports (*36*, *77*), the Axin_GBD competes with endogenous Axin and activates a Wnt transcriptional response (Figure 7C & S14). However, neither SUFU nor SUFU-GBD overexpression was able to induce luciferase expression (Figure 7C & S14), suggesting that SUFU cannot displace GSK3 from Axin in cells. This behavior may be a consequence of the large difference in GSK3 affinities: full length Axin binds with a *K*_d_ of ∼7.5 nM (*13*), while SUFU_GBD binds with a *K*_d_ of 0.8 µM (Figure 5), so SUFU would need to be present in concentrations ∼10^2^-fold in excess of Axin to compete for GSK3. Although the effect from Axin_GBD is well-established from prior studies (*36*, *77*), it is somewhat surprising that Axin_GBD (*K*_d_ = 0.3 µM, Figure S1A) activates a Wnt response while SUFU_GBD has no detectable effect. The moderately tighter Axin_GBD *K*_d_ could be sufficient, but we cannot exclude the possibility that different expression levels or protein trafficking for Axin_GBD and SUFU_GBD also play a role.

## Discussion

Our results identify SUFU and Axin as competitors that sequester GSK3 in distinct, pathway-specific complexes, which provides a mechanism to explain how GSK3 can be used to process distinct signaling responses in the Hh and Wnt pathways, respectively. Early work linking GSK3 to both Hh and Wnt led to speculation that distinct multi-protein complexes could enable responses to different upstream inputs (*55*, *56*, *78*), and our results provide direct support for this long-standing hypothesis. We also provide new insight into the underlying molecular mechanism used by GSK3 scaffolds to regulate kinase activity. We demonstrate here that both Axin and SUFU allosterically tune GSK3 active site interactions with substrates, which provides a mechanism to promote pathway-specific reactions (*13*). Our HDX-MS data identifies a network of conformational changes connecting the remote scaffold binding site to the GSK3 active site. This network was not detectable in the many previous x-ray crystal structures of GSK3, underscoring the value of HDX-MS to capture subtle structural perturbations in solution (*37*, *38*). Taken together, we have identified shared features of competing GSK3 scaffold proteins that allosterically regulate GSK3 activity and direct the shared kinase to alternative signaling outcomes.

Although competing scaffold proteins can help to insulate signaling networks with shared kinases, they also provide an alternative mechanism for crosstalk: an excess of one scaffold protein could outcompete other scaffolds and divert kinase signals. In the context of Wnt and Hh signaling, excess Axin or SUFU could inappropriately activate the other pathway by sequestering GSK3. However, we did not observe such crosstalk upon scaffold overexpression. We speculate that Wnt may be protected from SUFU overexpression by the relatively tight GSK3-binding affinity of Axin relative to SUFU. In contrast, the Hh pathway appears to be protected from Axin overexpression by a different mechanism. Hh pathway components are localized to the primary cilium (*51*, *52*), which could prevent interactions with other cytoplasmic proteins. Alternatively, disrupting GSK3 activity may not be sufficient to activate Gli-dependent transcription because Gli3^A^ is also necessary (Figure 7A). However, there are genes involved in spinal cord development that are activated solely upon relief of Gli3^R^ repression (*79–81*), and GSK3 knockouts activate Hh responses in mouse mammary tumor (*82*) and neural progenitor cells (*83*). Future work could explore whether Axin overexpression in these cell types can activate a Hh response.

An open question in cell signaling is why shared components are widespread (*84–86*). In principle, GSK3 could have duplicated and subfunctionalized to ensure independent processing in Hh and Wnt pathways, and there are many examples of kinases that diverged from shared common ancestors (*87–89*). The use of shared GSK3 in Hh and Wnt from flies to humans (*54–56*) suggests that there could be functional advantages, possibly by coordinating or integrating signals (*86*, *90*, *91*). Understanding the potential for signal integration via shared components remains an open challenge for the field. Beyond competition for GSK3, there are multiple potential Wnt and Hh connection points that could communicate between pathways (*92*). For example, SUFU has been reported to interact with β-catenin to negatively regulate Wnt signaling (*93*), and β-catenin may regulate Gli proteins to maintain Hh in the inactive state (*94*, *95*).

Beyond potential mechanisms for signaling pathway coordination and integration, the convergent features of SUFU and Axin highlight deep similarities between Hh and Wnt signaling. Previous work has identified convergent connections at the level of lipid-modified ligands, atypical GPCR receptors, intracellular transduction mediated by kinase inhibition, and transcriptional effectors regulated by proteolysis (*78*, *96–98*). Here we identify new parallels between Axin and SUFU as competing scaffolds that direct GSK3 activity towards pathway-specific transcription factors. Axin and SUFU also interact with many other signaling proteins and have putative functions in multiple steps of their respective pathways (*7*, *8*, *51–53*). In particular, Axin is part of a multi-protein destruction complex that also facilitates β-catenin degradation in the Wnt pathway (*7*, *8*), and future work could explore the potential role for SUFU in coordinating proteolysis of Gli3 in Hh signaling (*58*). These connections highlight a common regulatory logic between Hh and Wnt that may be important for enabling shared components to direct distinct signaling outcomes.

## Materials and Methods

### Protein expression constructs

The human Wnt pathway proteins GSK3β, β-catenin, and Axin, as well as all Axin truncations, were cloned and expressed as previously described (*13*). All sequences were cloned into E. coli expression vectors containing an N-terminal maltose binding protein (MBP) and a C-terminal His6 tag. Plasmids are listed in Table S2 & S3.

The open reading frame of all five potential scaffold proteins were purchased as synthesized linear DNA from Twist Bioscience and cloned into *E. coli* expression vectors containing an N-terminal maltose binding protein (MBP) and a C-terminal His6 tag.

To generate S45 phospho-primed β-catenin, CK1α was coexpressed with β-catenin, as previously described (*13*). GSK3 was coexpressed with human lambda phosphatase (lambda PPase) to ensure that GSK3 is not phosphorylated at Ser9 (*24*). Single point mutants of GSK3 were generated using multicomponent PCR assembly mutagenesis.

The Biotin-labeled MBP plasmid was constructed using a pET16b backbone containing an N-terminal AviTag and an N-terminal His tag in a dual expression cassette with the biotinylating enzyme BirA. Biotin-labeled MBP was used as an internal standard for TurboID experiments (see below).

### Protein expression and purification

For quantitative kinetic assays, the following proteins were expressed in Rosetta (DE3) pLysS E. coli cells via induction with 0.5 mM IPTG for 16 hours at 18 °C: GSK3, β-catenin, Axin, Axin_GBD (Axin_381-407_), and SUFU_GBD (SUFU_281-340_). GSK3 used in this study is co-expressed with lambda PPase so that GSK3 Ser9 is not phosphorylated. This GSK3 preparation retains activation loop phospho-Tyr216 (Figure S2) (*24*). Similarly, β-catenin used in this study was co-expressed with CK1α to ensure that β-catenin is phosphorylated at S45 (*13*, *24*, *33*). PPase and CK1α are co-expressed but are not co-purified with the proteins of interest.

For pulldown assays, Full-length SUFU, UBXN2B, FBXO42, MEA1, and DCP1B were expressed in Rosetta (DE3) pLysS E. coli cells via induction with 0.5 mM IPTG for 16 hours at 18 °C.

All constructs were purified via affinity chromatography using HisPur Ni-NTA resin (Thermo Scientific #PI88223) and amylose resin (NEB #E8021L) as previously described (*13*). Purified proteins were dialyzed into 20 mM Tris-HCl pH 8.0, 150 nM NaCl, 10% Glycerol, 2 mM DTT storage buffer at 4 °C, aliquoted, and stored at -80 °C. If necessary, proteins were concentrated using 30,000 MWCO Amicon ultra-15 centrifugal filter devices at 4 °C and 2000×g.

Because GSK3 was found to aggregate at high concentrations, stock solutions did not exceed 25 µM total GSK3 concentration. Protein concentrations were determined using a Bradford assay (Thermo Scientific #PI23238). Figure S15 shows purified proteins by SDS PAGE.

For mass spectrometry assays, GSK3 was further purified via size exclusion chromatography using a Superdex 200 increase 10/300GL column with 20 mM Tris-HCl pH 8.0, 150 nM NaCl, 10% Glycerol, 2 mM DTT as the running buffer. Monomeric GSK3 was isolated from dimeric and oligomerized GSK3 populations before being aliquoted and stored at -80 °C.

For biotin-labeled MBP, 200 mM biotin was added alongside 0.5 mM IPTG during induction at an OD_600_ of 0.6. The construct was then purified using the protocol described (*13*).

### Quantitative kinetic assays

All *in vitro* kinetic assays were performed at 25°C in kinase assay buffer (40 mM HEPES pH 7.4, 50 mM NaCl, 10 mM MgCl_2_, and 0.05% IGEPAL) in 60 µL total volume. Reactions were initiated with the introduction of ATP to a final concentration of 100 µM. This ATP concentration is saturating for all reactions. 10 µL reaction timepoint aliquots were taken at the times defined below and quenched in 5X SDS loading buffer and boiled at 95 °C for five minutes.

For reactions with GSK3 and pS45-β-catenin, timepoints were taken at 12, 30, 60, and 90 seconds. For reactions with F67A GSK3 and pS45-β-catenin, timepoints were taken at 5, 10, 15, and 20 minutes. Timepoints for reactions with F67A GSK3, pS45-β-catenin and Axin_GBD or SUFU_GBD were taken at 15, 30, 60, and 90 minutes. Reactions with GSK3 and unprimed β-catenin were taken at 15, 30, 60, and 90 minutes. For reactions with GSK3 and unprimed CREB peptide, timepoints were taken at 15, 30, 60, and 90 minutes.

In order to prevent gel smearing effects that occur at [β-catenin] ≥ 500 nM, gel samples containing 500 nM, 1 µM, and 2 µM β-catenin were diluted 4-fold in 1X SDS loading buffer. β-catenin phosphorylated by GSK3 at S33/S37/T41 was detected using a primary antibody that recognized all three phosphosites (Cell Signaling Technology #9561). This antibody was used for both S45 phosphoprimed and unprimed β-catenin substrates. Concentrations of phosphorylated β-catenin were determined by comparing western blot fluorescence signal intensities to an endpoint standard containing 50 nM phosphorylated β-catenin. 50 nM β-catenin endpoint was generated via phosphorylation of pS45-β-catenin as previously described (*13*). Briefly, a reaction containing 50 nM β-catenin, 100 nM GSK3, and 500 nM MiniAxin (Axin residues 381-513) was initiated with 100 µM ATP, quenched with 5X SDS loading buffer after 15 minutes, and boiled for 5 minutes (Figure S1C).

For reactions containing unprimed CREB peptide, CREB phosphorylated at S129 was detected using a phospho-specific primary antibody (ThermoFisher #PA5-36843). Concentrations of phosphorylated CREB were determined by comparing western blot fluorescence signal intensities to an endpoint standard containing 50 nM CREB phosphorylated at S129. The endpoint was generated using methods previously described (*13*).

Rate measurements were obtained from three independent reactions (distinct biological replicates). Phosphorylated product levels were quantified and analyzed using EmpiriaStudio 3.0.0.173 (Li-Cor). For each reaction, initial rates (*V*_obs_) were determined by fitting a linear model to the plot of [product] vs time. Kinetic parameters were determined by fitting V_obs_ vs [Substrate] data to the Michaelis-Menten equation *V_obs_* = *k*_cat_[E]_0_[S]/(*K*_M_ + [S]) using GraphPad Prism 10.2.3. Standard errors for *k*_cat_ and *K*_M_ reported in Table 1 are calculated from the non-linear least-squares fits. For reactions that showed no clear evidence of saturation (I.e. Axin_GBD), the data were fit to a linear kinetic model corresponding to *V_obs_* = (*k*_cat_/*K*_M_)[E]_0_[S].

Reactions with varying concentrations of SUFU_GBD or Axin_GBD were performed with 5 or 10 nM GSK3 and 50 nM pS45-β-catenin (subsaturating concentration) in the presence of varying concentrations of the GBD scaffold. The resulting V_obs_ vs [GBD] plots were fit to a kinetic model with two active enzymatic species (Figure 5 and S1), corresponding to the equation below. When reactions are performed at subsaturating substrate concentrations, the *K*_d_ corresponds to binding of the GBD to free GSK3. Standard errors for values reported in Table S1 are from non-linear least-squares fits to the equation below.

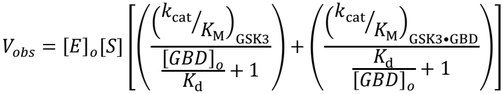

### Quantitative pulldown of target proteins using GSK3

To assess if potential scaffold proteins bind to GSK3, pulldowns were conducted using GST-GSK3 as the bait protein, with bait GST as a control for nonspecific binding. In triplicate, 2 µM GST-GSK3 or GST was incubated with 10 µM of each potential GSK3 scaffold protein (SUFU, DCP1b, FBXO42, UBXN2B, MEA1) in kinase kinetics buffer (40 mM HEPES pH 7.4, 50 mM NaCl, 10 mM MgCl2, and 0.05% IGEPAL) at a total volume of 100 µL. Samples were allowed to incubate for 1 hour at room temperature before 50 µL of a 1:1 slurry of glutathione Sepharose resin in kinetics buffer was added. The resulting resin slurry was allowed to incubate for 1 hour at 4 °C with end-over-end rotation. After which, the resin was washed 5X with 200 µL kinase kinetics buffer. The resulting washed resin was then boiled at 95 °C with 50 µL 5X SDS Dye for 10 minutes. Denatured proteins were then run on western blot, with anti-GST antibody used to detect bait protein (GST-GSK3 or GST) and anti-MBP antibody used to detect prey protein (Axin, SUFU, DCP1b, FBXO42, UBXN2B, MEA1). The amount of each prey protein pulled down in each experiment was normalized to the total amount of bait protein and averaged across 3 independent biological replicates.

To assess if Axin and SUFU compete for the same binding interface of GSK3, competitive pulldowns were conducted using GST-GSK3 as the bait protein with Axin and SUFU as competing prey proteins. As a negative control, a second set of pulldowns were conducted with Axin and MBP as competing prey proteins. In triplicate, 500 nM GST-GSK3 and 500 nM Axin were incubated with varying concentrations (30, 15, 12.5, 6.25, 3.125, 0 µM) SUFU or MBP in kinase kinetics buffer (40 mM HEPES pH 7.4, 50 mM NaCl, 10 mM MgCl2, and 0.05% IGEPAL) at a total volume of 100 µL. Samples were allowed to incubate for 1 hour at room temperature before 50 µL of a 1:1 slurry of glutathione Sepharose resin in kinetics buffer was added. The resulting resin slurry was allowed to incubate for 1 hour at 4 °C with end-over-end rotation. After which, the resin was washed 5X with 200 µL kinase kinetics buffer. The resulting washed resin was then boiled at 95 °C with 50 µL 5X SDS Dye for 10 minutes. Denatured proteins were then run on western blot, with anti-GST antibody used to detect bait protein (GST-) and anti-MBP antibody used to detect prey protein (SUFU or MBP). The ratio of each prey pulled down in each replicate was calculated and averaged across 3 independent biological replicates.

### Competition / Displacement pulldown of Axin and SUFU

To assess if SUFU can displace GSK3 from Axin *in vitro*, pulldowns were conducted using GST-GSK3 as the bait protein. In triplicate, 500 nM GST-GSK3 was incubated with 500 nM MBP-Axin and varying amounts (30, 15, 7.5, 3.75, 1.875, 0 µM) of either MBP-SUFU or MBP in kinase kinetics buffer (40 mM HEPES pH 7.4, 50 mM NaCl, 10 mM MgCl2, and 0.05% IGEPAL) at a total volume of 60 µL. Samples were allowed to incubate for 1 hour at room temperature before adding 40 µL of a 1:1 slurry of glutathione Sepharose resin in kinetics buffer. The resulting resin slurry was allowed to incubate for 1 hour at 4 °C with end-over-end rotation. The resin was then washed 5X with 200 µL kinase kinetics buffer. The resulting washed resin was then boiled at 95 °C with 50 µL 5X SDS Dye for 10 minutes. Denatured proteins were then run on western blot, with anti-GST antibody used to detect bait protein (GST-GSK3) and anti-MBP antibody used to detect prey protein (MBP-Axin or MBP-SUFU or negative control MBP). The ratio of each protein bound to GSK3 was calculated using the following equations:

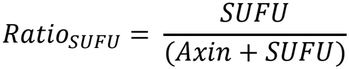

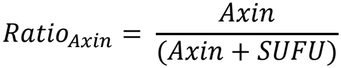

The following equations were used in the negative control pulldown to calculate for the ratio of GSK3 bound to MBP.

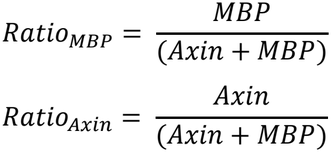

For all samples, ratios were calculated and averaged across 3 independent biological replicates.

### Hydrogen-deuterium exchange mass-spec (HDX-MS)

Samples of GSK3, both free and bound to Axin_GBD were prepared and analyzed following methods described previously (*99*). Briefly, concentrated stocks of both free GSK3 and GSK3•Axin_GBD complex were diluted 10-fold to a final concentration of 0.8 µM into 90 µL of deuterated PBS buffer (20 mM phosphate, 150 mM NaCl, 0.02% sodium azide, 1 mM EDTA pH 7.77, 85% D final) containing 0.2 nM bradykinin. Samples were incubated for either 3 seconds, 1 minute, 30 minutes, or 20 hours at 21 °C. An additional 3 second sample was collected on ice to mimic a 0.3 sec exchange timepoint at 21 °C. The GSK3 and Axin_GBD concentrations are ∼3-fold above the measured *K*_d_ of 0.3 µM for the GSK3•Axin_GBD binding interaction (Figure S1), ensuring that the GSK3 is in complex with Axin_GBD. A solution of ice cold 0.2% formic acid and 0.1% trifluoroacetic acid (TFA) was added to the solutions at each timepoint for a final pH of 2.5. Samples were then immediately frozen on ethanol/dry ice and stored at -80 °C until LC-MS analysis. Undeuterated samples and fully deuterated samples were prepared as previously described (*100*).

Deuterated samples were analyzed according to the protocol outlined previously (*100*). Briefly, a custom LEAP robot integrated with an LC-MS system was used for sample injection and processing. Inline digestion was performed using a Nepenthesin II column, and the resulting peptides were trapped on a Waters XSelect CSH C18 trap cartridge column and resolved over a Waters CSH C18 analytical column (1 x 50 mm, 1.7 µm) using a linear gradient over 20 minutes. Peptides were analyzed on a Thermo Orbitrap Ascend mass spectrometer and identified using data dependent MS/MS acquisition. All peptide spectra for both free GSK3 and the GSK3•Axin_GBD complex were exported to HDExaminer V3 (Trajan Scientific and Medical) to analyze deuterium incorporation. Statistically significant changes were identified using a hybrid significance criteria (*101*). All statistics and the full set of deuterium uptake results are included in Supplemental file S2. Integrated peak intensities indicated that GSK3 residue Tyr216 was predominantly phosphorylated (Figure S2), and only peptides with phospho-Tyr216 were included in the analysis. Changes in HDX were plotted on the GSK3β•Axin_383-402_ crystal structure (PDB 4NM0) by showing the sum difference in deuterium uptake across all timepoints between the free and bound states (Figure 2B). Coloring was applied using the complete list of peptides. Coloring for shorter peptides was applied last so that if a peptide with a large change in HDX overlaps a shorter peptide with a smaller change, the coloring indicating the larger change is applied only to the non-overlapping region of the longer peptide.

One alternative interpretation of the HDX-MS data is that differences in deuterium uptake in the GSK3 active site result from the formation of transient GSK3•GSK3 homodimers. Free GSK3 crystallizes as a homodimer with contacts at the active site (*31*), but this interface is not present in structures of the GSK3•Axin complex (*15*, *32*). Thus, Axin binding could alter deuterium uptake at the GSK3 active site simply by disrupting dimer formation. However, the 0.8 µM GSK3 and GSK3•Axin_GBD concentrations used in HDX-MS experiments were well below the *K*_d_ for GSK3 homodimer formation (estimated to be ≥5 µM based on crosslinking data provided in (*39*)). Also, we used size exclusion chromatography to purify monomeric GSK3 (see Methods). Therefore, the observed structural perturbations in the active site are unlikely to be due to the formation or breaking of GSK3•GSK3 homodimers.

### Cell lines

Cell culture experiments were performed with HEK293 cells (ATCC #CRL-1573, RRID:CVCL_0045), LPP-iCasp9-Blast HEK293T cells (*102*), NIH/3T3 Flp-in cells (*62*), and Bar Luc cells (*103*). Cell cultures were tested monthly for mycoplasma contamination (Southern Biotech #13100–01).

### Cell culture plasmids

Plasmids for transient transfection were generated using the pCDNA 3.1(+) backbone, which contains a C-terminal mCherry tag. These plasmids include: Axin, Axin_GBD, SUFU, SUFU with a C-terminal FLAG tag, SUFU_GBD, and SUFUΔGBD with a C-terminal FLAG tag. The plasmid encoding PKIa(5–24) includes the canonical sequence “TDVETTYADFIASGRTGRRNAIHD” and was cloned into the pEF5 FRT backbone. Plasmids used in genome integration into HEK293T Lenti Landing Pad cell lines were generated using an ATTB backbone (*104*). These constructs include TurboID-GSK and TurboID-GSK-GBD. For both TurboID-GSK and TurboID-GSK-GBD, the C-terminus of TurboID biotin ligase and the N-terminus of GSK3 were linked using a 5X GS linker. For TurboID-GSK-GBD, the C-terminus of GSK3 was linked to the GBD of Axin (residues 381-407) using a 46 amino acid linker from the pMAL-p2X plasmid (New England Biolabs).

### Cell culture experiments

Pulldown of SUFU from cellular lysate was conducted in HEK293T cells. Cells were plated at 0.2×10^6^ cells/mL in a 6-well plate, into 12 wells in total. In triplicate, each well was transfected using 6 µL of Fugene6 and 2 µg total plasmid DNA. Cells were transfected with 2 µg SUFU-FLAG, 2 µg SUFUΔGBD-FLAG, or dual transfections containing 1 µg SUFU-FLAG and 1 µg Axin plasmids, as well as 1 µg SUFU-FLAG and 1 µg Axin_GBD plasmids. 24 hours after transfection, cells were lysed using modified RIPA (50 mM Tris-HCl, 150 mM NaCI, 1% NP-40 (v/v), 0.25% Na-deoxycholate (w/v), 1mM EDTA, 10mM NaF, 5% glycerol (v/v), pH 7.8) containing HALT protease inhibitor cocktail (100x, ThermoFisher #78440). Lysates were then mixed with 50 µL of a 1:1 slurry of anti-FLAG resin (ThermoFisher #A36801) in modified RIPA and allowed to incubate for 1 hour at 4 °C with end-over-end rotation. Following a 1-hour incubation, resin was then washed 3 times with 200 µL of modified RIPA; after which, 50 µL of 2X SDS dye was added directly to the resin bed and boiled at 95 °C for 10 minutes. The resulting solutions were then analyzed by western blot, using antibodies to detect the FLAG tag present on both SUFU and SUFUΔGBD (Cell Signaling Technology #8146S), as well as endogenous GSK3 (Cell Signaling Technology #12456S). The amount of GSK3 isolated from each pulldown was normalized to the amount of FLAG-containing SUFU construct in each lane to allow for comparisons between experiments. The resulting pulldown values were then normalized to the SUFU-FLAG only control.

Experiments to determine the Hh transcriptional response of Axin or Axin_GBD overexpression via a Gli-nanoluc transcriptional reporter assay (*62*) were conducted in NIH/3T3 Flp-in cells. 0.9×10^6^ cells/mL were plated into a 24 well plate using 10% FBS DMEM. 24 hours after plating, media was reduced to 0.5 mL, and cells were transfected with 250 ng of total DNA in triplicate as follows: 62.5 ng 8x Gli NanoLuc reporter plasmid, 62.5 ng PGK-Firefly Luciferase reporter plasmid, and 125 ng of one of the following (Axin, Axin_GBD, PKI, or mCherry). For cells receiving drug treatment, 125 ng of GFP was transfected as an overexpression control. 250 ng of total DNA was transfected into each well in 100 µL Opti-MEM with 0.75 µL Mirus TransIT2020. Following transfection, cells were allowed to divide until 100% confluency was reached. Cells were then placed into FBS + 0.5% DMEM, and conditions receiving drug treatment were treated with 1 µM SAG21K (*62*) (a more potent version of SAG) or an equal volume of DMSO. Luciferase activity was measured 24 hours after drug treatment using the Nano-Glo dual luciferase assay kit (Promega) on a Berthold Centro XS3 luminometer.

Experiments to determine the Wnt transcriptional response were conducted in NIH/3T3 Flp-in cells or HEK293 β-catenin activity reporter (BAR) luciferase cell lines (*103*). In NIH/3T3 Flp-in cells, 0.1×10^6^ cells/mL were plated into a 24 well plate using 10% FBS DMEM, 4.5 mg/mL glucose, 1x MEM NEAA (Gibco #11140-050), 1 mM sodium pyruvate, and 2 mM glutamine. 24 hours after plating, cells were transfected with 1 µg of total DNA in triplicate as follows: 0.25 µg SuperTopFlash NanoLuc reporter plasmid (Table S3), 0.25 µg PGK-Firefly Luciferase reporter plasmid, and 0.5 µg of one of the following (Axin, Axin_GBD, SUFU, SUFU_GBD, or mCherry). 1 µg of total DNA was transfected into each well in 50 µL Opti-MEM with 3 µL lipofectamine 3000 and 2 µL of P3000 (Thermo Fisher #L3000008). 18 hours after transfection, media volume was reduced to 50 µL and 50 µL of SteadyGlo luciferase assay reagent (Promega #E2510) was added to each well. The entire contents of each well were transferred to an opaque black 96 well plate and luminescence was detected using a PerkinElmer Envision plate reader. Then an additional 50 µL of NanoDLR Stop & Glo reagent (Promega #N1610) was added to each well and incubated for 10 min. Luminescence was then detected again using a PerkinElmer Envision plate reader. The NanoDLR reading for each well was normalized to its SteadyGlo reading. Values are reported in arbitrary units.

For Wnt reporter experiments in HEK293 BAR cells, 0.2×10^6^ cells/mL were plated into a 12 well plate using 10% FBS DMEM. 12 hours after plating, cells were transfected with 3 µL Fugene6 and 1 µg of plasmids containing either SUFU, SUFU_GBD, Axin_GBD, or GFP in triplicate. 18 hours after transfection, 1 mL of luciferase SteadyGlo activation solution (Promega #E2510) was added to each well. 200 µL of the resulting solution was then transferred to an opaque black 96 well plate and luminescence was detected using a PerkinElmer Envision plate reader. Values are reported in relative luciferase units, which is an arbitrary scale that is created by the PerkinElmer Envision plate reader.

### TurboID stable cell line generation

Stable cell lines containing both TurboID-GSK and TurboID-GSK-Axin_GBD fusion were generated in the HEK293T Lenti Landing Pad cell line (*102*). Cells were maintained in high glucose DMEM (Fisher Scientific #11-965-092) supplemented with 10% FBS (Fisher Scientific #11-082-147) and 2 µg/mL doxycycline (Fisher Scientific #BP26531).

To integrate both TurboID-GSK and TurboID-GSK-Axin_GBD fusion, HEK293T LLP cells were plated in a 6-well plate at a concentration of 0.5×10^6^ cells/mL in 10% FBS DMEM with no doxycycline. 24 hours after plating, cells were transfected with 1.7ug TurboID-containing plasmid, 0.2 µg pCAG-NLS-Bxb1 (Addgene #51271) + 0.2 µg pMAX-GFP (Addgene #177825) using 7.8 µL of Fugene6 (Promega #E2691) in 200 µL of OptiMEM (Fisher Scientific #51-985-034). 24-hours after transfection, cells were expanded into a T-75 flask with fresh 10% FBS DMEM media containing 2 µg/mL doxycycline to induce expression of genome-integrated constructs. 48 hours after doxycycline induction, recombined cells were selected by supplementing the media with 10 nM AP1903 (Fisher Scientific #61-305). 4 hours after selection, cells were washed with DPBS (Fisher Scientific #14-040-141) and supplemented with 10% FBS DMEM media containing 2 µg/mL doxycycline. The resulting TurboID-GSK and TurboID-GSK-Axin_GBD fusion cell lines were expanded, and frozen in 10% DMSO.

### TurboID experimental protocol

Both TurboID-GSK and TurboID-GSK-Axin_GBD fusion cell lines were passaged twice in 10% FBS DMEM containing 2 ug/mL doxycycline before expanding to five poly-D-Lysine treated 15 cm dishes at a density of 2×10^6^ cells/mL. Three days after plating, the media was exchanged for 10% FBS DMEM with 2 µg/mL containing 200 µM Biotin. 30 minutes after biotin introduction (see Figure S7B for biotin incorporation timecourse), media was removed, cells were washed twice with DPBS, and lysed with 250 µL modified RIPA (50 mM Tris-HCl, 150 mM NaCI, 1% NP-40 (v/v), 0.25% Na-deoxycholate (w/v), 1 mM EDTA, 10 mM NaF, 5% glycerol (v/v), pH 7.8) containing HALT protease inhibitor cocktail (100x, ThermoFisher #78440). Samples were allowed to rotate end-over-end for one hour to complete lysis. After which, samples were centrifuged at 13,000×g for 10 minutes at 4 °C, and the soluble fraction was isolated. The protein concentration of each sample was determined using a Pierce BCA protein detection kit (Fisher Scientific #PI23225) and the amount of protein (in mg) was normalized across all samples. Then, 0.1 µg of biotinylated MBP was added to each sample as an internal standard. 100 µL of streptavidin beads (Fisher Scientific #PI20349) were added to each sample and allowed to rotate end-over-end at 4 °C for 18 hours. The streptavidin beads were washed twice with RIPA lysis buffer, once with 1 M KCl, once with 0.1 M Na2CO3, once with 2 M urea in 10 mM Tris pH 8.0, twice in RIPA lysis buffer, once in 50 mM Tris pH 7.5, and finally twice with 2 M urea in 50 mM Tris pH 7.5. Between all washes, beads were centrifuged at 2000×g for 5 s. After the last wash, 2 M urea in 50 mM Tris pH 7.5 was removed, and streptavidin beads were resuspended in the same buffer with the addition of 1 mM DTT and 0.4 µg trypsin. Digestion of bead-captured proteins was then performed in a thermomixer at 25 °C for 1 hr at 1000 rpm. After which, the supernatant was removed and transferred to a fresh tube. Beads were washed twice in 2 M Urea, 50 mM Tris pH 7.5, and the washes were combined with the isolated digested proteins. Disulfide bonds of the resulting peptides were reduced by adding 4 mM DTT to the resulting solution and allowed to incubate for 30 minutes at 25 °C while shaking at 1000 rpm. The peptide solution was then alkylated with the addition of 10 mM Iodoacetamide followed by an incubation for 45 minutes at 25 °C while shaking at 1000 rpm. An additional 0.5 µg of trypsin was then added to ensure complete digestion of all proteins, which proceeded overnight at 25 °C while shaking at 1000 rpm. Samples were then prepared for mass spec analysis as previously described (*43*).

### Nano Liquid Chromatography (LC)-MS analysis

Peptide samples were separated on an EASY-nLC 1200 System (Thermo Fisher Scientific) using 20 cm long fused silica capillary columns (100 µm ID, laser pulled in-house with Sutter P-2000, Novato CA) packed with 3 µm 120 Å reversed phase C18 beads (Dr. Maisch, Ammerbuch, DE). The LC gradient was 90 min long with 6–45% B at 300 nL/min. LC solvent A was 0.5% (v/v) aq. acetic acid and LC solvent B was 80% acetonitrile in 0.5% (v/v) acetic acid. Mass spectrometry data was collected with a Thermo Fisher Scientific Orbitrap Fusion Lumos using a data-independent acquisition (DIA) method with a 120K resolution Orbitrap MS1 scan and 12 m/z isolation window, 30K resolution Orbitrap MS2 scans for precursors from 400-1000 m/z. Data .raw files were converted to .mzML using MSConvert 3.0.24285 and spectral libraries built using MSFragger-DIA (PMID: 28394336) (*105*) with FragPipe version 22.0 and MSFragger version 4.1, with quantification through DIA-NN version 1.8.2 (*106*). The database search was against the UniProt human database (downloaded 07-26-2023) with supplemental spike-in of common contaminants, containing 42440 sequences and 42440 reverse-sequence decoys, as well as the sequence for *E. coli* maltose binding protein (MBP). For the MSFragger analysis, both precursor and (initial) fragment mass tolerances were set to 20 ppm. Spectrum deisotoping, mass calibration, and parameter optimization were enabled. Enzyme specificity was set to “stricttrypsin” and “lysc” and up to two missed cleavages were allowed. Biotinylation of lysine, -226.07759 was set as a variable modification and carbamidomethylation of cysteine, -57.02146 was set as a fixed modification. The maximum number of variable modifications per peptide was set to 3. FragPipe/DIA-NN output files were processed and analyzed. Only faithfully identified proteins that contained peptides found in all 10 runs were used in subsequent analysis. For each run, the intensities of each protein were normalized to the intensity of the internal MBP standard. Following normalization, all five replicates for each condition were averaged, and a p-value was calculated for each protein between the five replicates from GSK and the five replicates from GSK-GBD using a two-tailed, unpaired t-test with unequal variance. To find proteins that are under-enriched in the presence of GBD, a fold-change between the intensity value from GSK and the intensity value from GSK-GBD was calculated for each protein, as well as a -log_10_ p-value. Proteins with a log_2_(fold-change) < -0.5 and -log_10_(p-value) ≥ 2 (i.e. p-value ≤ 0.01) were selected for further analysis.

### BindScore calculation

Bindscore was calculated using five structures of the target protein in complex with GSK3, generated using the alphafold3 webserver. A custom-made python script was then used to generate the bindscore of the target protein, which has been made accessible in the supplementary information. The bindscore calculating script defines the residues within the Axin binding interface of GSK3. It then uses both the .json summary file from each structure, as well as the .cif structure file to calculate the PAE and distance from each residue in the Axin binding interface to each residue in the target protein and multiplies these two values. For each residue in the Axin binding interface, the lowest score is stored. The final bindscore for the structure is the average of scores across all residues in the Axin binding interface. This process is repeated for all five available structures of the target protein in complex with GSK3, and the average and standard deviation of all five bindscores is calculated to give a final score.

## Supporting information

S2 HDX data

S3 TurboID data

S4 TurboID GO annotations

S5 python bindscore script

## Acknowledgements

We thank Claude Beltejar for running Mass-spec TurboID interactome proteomics samples. We thank members of the Zalatan group and David Virshup for comments and discussion. We thank the anonymous peer reviewers for constructive and thorough comments.

## Author contributions

N.J., M.Gavagan, D.S.B., H.R.H., and J.G.Z. conceived and designed experiments. N.J., H.R.H., and S.Y.Z. performed quantitative kinetic assays. D.S.B., D.J.M., S.-E.O., N.J., and H.R.H. performed TurboID data collection and analysis. M.Gavagan, N.J., and M.Guttman collected and analyzed HDX-MS datasets. N.J., M.M.L.N. and J.H.K. performed cell culture assays. J.-F.Z. and B.R.M. performed Hh pathway luciferase reporter assays. N.J. and J.G.Z. drafted the manuscript with input from all authors.

## Data and materials availability

Data reported in this work are available in the source data file (Data file S1) supplied as supplementary information. HDX-MS datasets for GSK3 and the GSK3-Axin_GBD complex have been deposited to the ProteomeXchange PRIDE server under accession number PXD076433. TurboID interactome labeling of the GSK3 and GSK3-AxinGBD interactomes have been deposited have been deposited to the ProteomeXchange PRIDE server under accession number PXD075320. Code used to calculate BindScore values is supplied as an ipynb file (Supplemental file S5).

## Supplementary materials

Figures S1 to S15

Table S1 to S3

Figure data file S1

HDXMS peptide datafile S2

TurboID interactome labeling DIANN datafile S3

TurboID overenriched proteins GO-annotations datafile S4

BindScore .ipynb file S5

## References

1. C. Sutherland, What Are the bona fide GSK3 Substrates? Int. F. Alzheimer’s Dis. 2011, 505607 (2011).

2. O. Kaidanovich-Beilin, J. R. Woodgett, GSK-3: Functional Insights from Cell Biology and Animal Models. Front. Mol. Neurosci. 4 (2011).

3. E. Beurel, S. F. Grieco, R. S. Jope, Glycogen synthase kinase-3 (GSK3): regulation, actions, and diseases. Pharmacol. Ther. 148, 114–131 (2015).

4. R. Nusse, H. Clevers, Wnt/g-Catenin Signaling, Disease, and Emerging Therapeutic Modalities. Cell 169, 985–999 (2017).

5. B. T. MacDonald, K. Tamai, X. He, Wnt/g-Catenin Signaling: Components, Mechanisms, and Diseases. Dev. Cell 17, 9–26 (2009).

6. M. M. Maurice, S. Angers, Mechanistic insights into Wnt–g-catenin pathway activation and signal transduction. Nat. Rev. Mol. Cell Biol. 26, 371–388 (2025).

7. D. Kimelman, W. Xu, g-Catenin destruction complex: insights and questions from a structural perspective. Oncogene 25, 7482–7491 (2006).

8. J. L. Stamos, W. I. Weis, The g-Catenin Destruction Complex. Cold Spring Harb. Perspect. Biol. 5, a007898 (2013).

9. M. Molenaar, M. van de Wetering, M. Oosterwegel, J. Peterson-Maduro, S. Godsave, V. Korinek, J. Roose, O. Destrée, H. Clevers, XTcf-3 Transcription Factor Mediates g-Catenin-Induced Axis Formation in Xenopus Embryos. Cell 86, 391–399 (1996).

10. J. Behrens, J. P. von Kries, M. Kühl, L. Bruhn, D. Wedlich, R. Grosschedl, W. Birchmeier, Functional interaction of g-catenin with the transcription factor LEF-1. Nature 382, 638–642 (1996).

11. S. Ikeda, S. Kishida, H. Yamamoto, H. Murai, S. Koyama, A. Kikuchi, Axin, a negative regulator of the Wnt signaling pathway, forms a complex with GSK-3g and g-catenin and promotes GSK-3g-dependent phosphorylation of g-catenin. EMBO F. 17, 1371–1384 (1998).

12. A. Kikuchi, H. Yamamoto, A. Sato, S. Matsumoto, New insights into the mechanism of Wnt signaling pathway activation. Int. Rev. Cell Mol. Biol. 291, 21–71 (2011).

13. M. Gavagan, E. Fagnan, E. B. Speltz, J. G. Zalatan, The Scaffold Protein Axin Promotes Signaling Specificity within the Wnt Pathway by Suppressing Competing Kinase Reactions. Cell Syst. 10, 515–525.e5 (2020).

14. C. S. Cselenyi, K. K. Jernigan, E. Tahinci, C. A. Thorne, L. A. Lee, E. Lee, LRP6 transduces a canonical Wnt signal independently of Axin degradation by inhibiting GSK3’s phosphorylation of g-catenin. Proc. Natl. Acad. Sci. 105, 8032–8037 (2008).

15. J. L. Stamos, M. L.-H. Chu, M. D. Enos, N. Shah, W. I. Weis, Structural basis of GSK-3 inhibition by N-terminal phosphorylation and by the Wnt receptor LRP6. eLife 3, e01998 (2014).

16. D. Wang, B. Eraslan, T. Wieland, B. Hallström, T. Hopf, D. P. Zolg, J. Zecha, A. Asplund, L.-H. Li, C. Meng, M. Frejno, T. Schmidt, K. Schnatbaum, M. Wilhelm, F. Ponten, M. Uhlen, J. Gagneur, H. Hahne, B. Kuster, A deep proteome and transcriptome abundance atlas of 29 healthy human tissues. Mol. Syst. Biol. 15, e8503 (2019).

17. E. Lee, A. Salic, R. Krüger, R. Heinrich, M. W. Kirschner, The roles of APC and Axin derived from experimental and theoretical analysis of the Wnt pathway. PLoS Biol. 1, E10 (2003).

18. C. Sutherland, I. A. Leighton, P. Cohen, Inactivation of glycogen synthase kinase-3g by phosphorylation: new kinase connections in insulin and growth-factor signalling. Biochem. F. 296, 15–19 (1993).

19. D. A. E. Cross, D. R. Alessi, P. Cohen, M. Andjelkovich, B. A. Hemmings, Inhibition of glycogen synthase kinase-3 by insulin mediated by protein kinase B. Nature 378, 785–789 (1995).

20. V. W. Ding, R.-H. Chen, F. McCormick, Differential Regulation of Glycogen Synthase Kinase 3g by Insulin and Wnt Signaling*. *F*. Biol. Chem. 275, 32475–32481 (2000).

21. E. J. McManus, K. Sakamoto, L. J. Armit, L. Ronaldson, N. Shpiro, R. Marquez, D. R. Alessi, Role that phosphorylation of GSK3 plays in insulin and Wnt signalling defined by knockin analysis. EMBO F. 24, 1571–1583 (2005).

22. S. S. Ng, T. Mahmoudi, E. Danenberg, I. Bejaoui, W. de Lau, H. C. Korswagen, M. Schutte, H. Clevers, Phosphatidylinositol 3-Kinase Signaling Does Not Activate the Wnt Cascade. *F*. Biol. Chem. 284, 35308–35313 (2009).

23. M. J. Cantoria, E. Alizadeh, J. Ravi, R. P. Varghese, N. Bunnag, K. W. Pond, A. N. Kettenbach, Y. Ahmed, A. L. Paek, J. J. Tyson, K. Doubrovinski, E. Lee, C. A. Thorne, Feedback in the g-catenin destruction complex imparts bistability and cellular memory. Proc. Natl. Acad. Sci. 120, e2208787120 (2023).

24. M. Gavagan, N. Jameson, J. G. Zalatan, The Axin scaffold protects the kinase GSK3g from cross-pathway inhibition. eLife 12, e85444 (2023).

25. J. L. Whiting, P. J. Nygren, B. J. Tunquist, L. K. Langeberg, O.-M. Seternes, J. D. Scott, Protein Kinase A Opposes the Phosphorylation-dependent Recruitment of Glycogen Synthase Kinase 3g to A-kinase Anchoring Protein 220. *F*. Biol. Chem. 290, 19445–19457 (2015).

26. N.-S. Wu, Y.-F. Lin, I. C. Ma, H.-J. Ko, Y.-R. Hong, Many faces and functions of GSKIP: a temporospatial regulation view. Cell. Signal. 97, 110391 (2022).

27. S.-L. Howng, C.-C. Hwang, C.-Y. Hsu, M.-Y. Hsu, C.-Y. Teng, C.-H. Chou, M.-F. Lee, C.-H. Wu, S.-J. Chiou, A.-S. Lieu, J.-K. Loh, C.-N. Yang, C.-S. Lin, Y.-R. Hong, Involvement of the residues of GSKIP, AxinGID, and FRATtide in their binding with GSK3g to unravel a novel C-terminal scaffold-binding region. Mol. Cell. Biochem. 339, 23–33 (2010).

28. G. M. Thomas, S. Frame, M. Goedert, I. Nathke, P. Polakis, P. Cohen, A GSK3-binding peptide from FRAT1 selectively inhibits the GSK3-catalysed phosphorylation of Axin and g-catenin. FEBS Lett. 458, 247–251 (1999).

29. Y. Kise, A. Morinaka, S. Teglund, H. Miki, Sufu recruits GSK3g for efficient processing of Gli3. Biochem. Biophys. Res. Commun. 387, 569–574 (2009).

30. K. Takenaka, Y. Kise, H. Miki, GSK3g positively regulates Hedgehog signaling through Sufu in mammalian cells. Biochem. Biophys. Res. Commun. 353, 501–508 (2007).

31. R. Dajani, E. Fraser, S. M. Roe, N. Young, V. Good, T. C. Dale, L. H. Pearl, Crystal Structure of Glycogen Synthase Kinase 3g: Structural Basis for Phosphate-Primed Substrate Specificity and Autoinhibition. Cell 105, 721–732 (2001).

32. R. Dajani, E. Fraser, S. M. Roe, M. Yeo, V. M. Good, V. Thompson, T. C. Dale, L. H. Pearl, Structural basis for recruitment of glycogen synthase kinase 3g to the axin—APC scaffold complex. EMBO F. 22, 494–501 (2003).

33. M. D. Enos, M. Gavagan, N. Jameson, J. G. Zalatan, W. I. Weis, Structural and functional effects of phosphopriming and scaffolding in the kinase GSK-3g. Sci. Signal. 17, eado0881 (2024).

34. B. W. Doble, S. Patel, G. A. Wood, L. K. Kockeritz, J. R. Woodgett, Functional redundancy of GSK-3a and GSK-3g in Wnt/g-catenin signaling shown by using an allelic series of embryonic stem cell lines. Dev. Cell 12, 957–971 (2007).

35. K. W. Cormier, B. Larsen, A.-C. Gingras, J. R. Woodgett, Interactomes of Glycogen Synthase Kinase-3 Isoforms. F. Proteome Res. 22, 977–989 (2023).

36. C. M. Hedgepeth, M. A. Deardorff, K. Rankin, P. S. Klein, Regulation of Glycogen Synthase Kinase 3g and Downstream Wnt Signaling by Axin. Mol. Cell. Biol. 19, 7147–7157 (1999).

37. E. A. Hodge, M. A. Benhaim, K. K. Lee, Bridging protein structure, dynamics, and function using hydrogen/deuterium-exchange mass spectrometry. Protein Sci. 29, 843–855 (2020).

38. M. Benhaim, K. K. Lee, M. Guttman, Tracking Higher Order Protein Structure by Hydrogen-Deuterium Exchange Mass Spectrometry. Protein Pept. Lett. 26, 16–26 (2019).

39. E. Fraser, N. Young, R. Dajani, J. Franca-Koh, J. Ryves, R. S. B. Williams, M. Yeo, M.-T. Webster, C. Richardson, M. J. Smalley, L. H. Pearl, A. Harwood, T. C. Dale, Identification of the Axin and Frat binding region of glycogen synthase kinase-3. *F*. Biol. Chem. 277, 2176–2185 (2002).

40. A. P. Kornev, S. S. Taylor, Dynamics-Driven Allostery in Protein Kinases. Trends Biochem. Sci. 40, 628–647 (2015).

41. R. Ilouz, N. Kowalsman, M. Eisenstein, H. Eldar-Finkelman, Identification of Novel Glycogen Synthase Kinase-3g Substrate-interacting Residues Suggests a Common Mechanism for Substrate Recognition *. *F*. Biol. Chem. 281, 30621–30630 (2006).

42. T. C. Branon, J. A. Bosch, A. D. Sanchez, N. D. Udeshi, T. Svinkina, S. A. Carr, J. L. Feldman, N. Perrimon, A. Y. Ting, Efficient proximity labeling in living cells and organisms with TurboID. Nat. Biotechnol. 36, 880–887 (2018).

43. K. F. Cho, T. C. Branon, N. D. Udeshi, S. A. Myers, S. A. Carr, A. Y. Ting, Proximity labeling in mammalian cells with TurboID and split-TurboID. Nat. Protoc. 15, 3971–3999 (2020).

44. A. Mair, S.-L. Xu, T. C. Branon, A. Y. Ting, D. C. Bergmann, Proximity labeling of protein complexes and cell-type-specific organellar proteomes in Arabidopsis enabled by TurboID. eLife 8, e47864 (2019).

45. F. Fagotto, E. Jho, L. Zeng, T. Kurth, T. Joos, C. Kaufmann, F. Costantini, Domains of Axin Involved in Protein–Protein Interactions, Wnt Pathway Inhibition, and Intracellular Localization. F. Cell Biol. 145, 741–756 (1999).

46. R. Kulikov, K. A. Boehme, C. Blattner, Glycogen Synthase Kinase 3-Dependent Phosphorylation of Mdm2 Regulates p53 Abundance. Mol. Cell. Biol. 25, 7170–7180 (2005).

47. S. H. Park, Y. Xu, Y.-S. Park, J. T. Seo, M. C. Gye, Glycogen Synthase Kinase-3 Isoform Variants and Their Inhibitory Phosphorylation in Human Testes and Spermatozoa. World F. Mens Health 41, 215–226 (2023).

48. D. Hajka, B. Budziak, Ł. Pietras, P. Duda, J. A. McCubrey, A. Gizak, GSK3 as a Regulator of Cytoskeleton Architecture: Consequences for Health and Disease. Cells 10, 2092 (2021).

49. L. Sun, L. Shi, W. Li, W. Yu, J. Liang, H. Zhang, X. Yang, Y. Wang, R. Li, X. Yao, X. Yi, Y. Shang, JFK, a Kelch domain-containing F-box protein, links the SCF complex to p53 regulation. Proc. Natl. Acad. Sci. U. S. A. 106, 10195–10200 (2009).

50. E. W. Sayers, J. Beck, E. E. Bolton, J. R. Brister, J. Chan, R. Connor, M. Feldgarden, A. M. Fine, K. Funk, J. Hoffman, S. Kannan, C. Kelly, W. Klimke, S. Kim, S. Lathrop, A. Marchler-Bauer, T. D. Murphy, C. O’Sullivan, E. Schmieder, Y. Skripchenko, A. Stine, F. Thibaud-Nissen, J. Wang, J. Ye, E. Zellers, V. A. Schneider, K. D. Pruitt, Database resources of the National Center for Biotechnology Information in 2025. Nucleic Acids Res. 53, D20–D29 (2024).

51. J. Briscoe, P. P. Thérond, The mechanisms of Hedgehog signalling and its roles in development and disease. Nat. Rev. Mol. Cell Biol. 14, 416–429 (2013).

52. J. H. Kong, C. Siebold, R. Rohatgi, Biochemical mechanisms of vertebrate hedgehog signaling. Development 146, dev166892 (2019).

53. C. Hui, S. Angers, Gli Proteins in Development and Disease. Annu. Rev. Cell Dev. Biol. 27, 513–537 (2011).

54. D. Tempé, M. Casas, S. Karaz, M.-F. Blanchet-Tournier, J.-P. Concordet, Multisite Protein Kinase A and Glycogen Synthase Kinase 3g Phosphorylation Leads to Gli3 Ubiquitination by SCFgTrCP. Mol. Cell. Biol. 26, 4316–4326 (2006).

55. M. A. Price, D. Kalderon, Proteolysis of the Hedgehog Signaling Effector Cubitus interruptus Requires Phosphorylation by Glycogen Synthase Kinase 3 and Casein Kinase 1. Cell 108, 823–835 (2002).

56. J. Jia, K. Amanai, G. Wang, J. Tang, B. Wang, J. Jiang, Shaggy/GSK3 antagonizes Hedgehog signalling by regulating Cubitus interruptus. Nature 416, 548–552 (2002).

57. J. T. Happ, C. D. Arveseth, J. Bruystens, D. Bertinetti, I. B. Nelson, C. Olivieri, J. Zhang, D. S. Hedeen, J.-F. Zhu, J. L. Capener, J. W. Bröckel, L. Vu, C. C. King, V. L. Ruiz-Perez, X. Ge, G. Veglia, F. W. Herberg, S. S. Taylor, B. R. Myers, A PKA inhibitor motif within SMOOTHENED controls Hedgehog signal transduction. Nat. Struct. Mol. Biol. 29, 990–999 (2022).

58. D. M. Stone, M. Murone, S.-M. Luoh, W. Ye, M. P. Armanini, A. Gurney, H. Phillips, J. Brush, A. Goddard, F. J. de Sauvage, A. Rosenthal, Characterization of the human Suppressor of fused, a negative regulator of the zinc-finger transcription factor Gli. F. Cell Sci. 112, 4437–4448 (1999).

59. Y. Zhang, L. Fu, X. Qi, Z. Zhang, Y. Xia, J. Jia, J. Jiang, Y. Zhao, G. Wu, Structural insight into the mutual recognition and regulation between Suppressor of Fused and Gli/Ci. Nat. Commun. 4, 2608 (2013).

60. A. L. Cherry, C. Finta, M. Karlström, Q. Jin, T. Schwend, J. Astorga-Wells, R. A. Zubarev, M. Del Campo, A. R. Criswell, D. de Sanctis, L. Jovine, R. Toftgård, Structural basis of SUFU-GLI interaction in human Hedgehog signalling regulation. Acta Crystallogr. D Biol. Crystallogr. 69, 2563–2579 (2013).

61. A. J. Bardwell, U. Arif, A. Salgado, F. Muhammad, C. N. Salinas Auris, L. Bardwell, An expanded structural and biochemical map of GLI-SUFU recognition identifies binding-defective disease variants. *F*. Biol. Chem., 113806 (2026).

62. M. F. Walker, J. Zhang, W. Steiner, P.-I. Ku, J.-F. Zhu, Z. Michaelson, Y.-C. Yen, A. Lee, A. B. Long, M. J. Casey, A. Poddar, I. B. Nelson, C. D. Arveseth, F. Nagel, R. Clough, S. LaPotin, K. M. Kwan, S. Schulz, R. A. Stewart, J. J. G. Tesmer, T. Caspary, R. Subramanian, X. Ge, B. R. Myers, GRK2 kinases in the primary cilium initiate SMOOTHENED-PKA signaling in the Hedgehog cascade. PLOS Biol. 22, e3002685 (2024).

63. A. E. Gómez, A. K. Christman, J. C. V. D. Weghe, M. Finn, D. Doherty, Systematic analysis of cilia characteristics and Hedgehog signaling in five immortal cell lines. PLOS ONE 17, e0266433 (2022).

64. P. Niewiadomski, A. Zhujiang, M. Youssef, J. A. Waschek, Interaction of PACAP with Sonic hedgehog reveals complex regulation of the Hedgehog pathway by PKA. Cell. Signal. 25, 2222–2230 (2013).

65. R. Iglesias-Bartolome, D. Torres, R. Marone, X. Feng, D. Martin, M. Simaan, M. Chen, L. S. Weinstein, S. S. Taylor, A. A. Molinolo, J. S. Gutkind, Inactivation of a Gas–PKA tumour suppressor pathway in skin stem cells initiates basal-cell carcinogenesis. Nat. Cell Biol. 17, 793–803 (2015).

66. Z. Zhao, R. T. H. Lee, G. V. Pusapati, A. Iyu, R. Rohatgi, P. W. Ingham, An essential role for Grk2 in Hedgehog signalling downstream of Smoothened. EMBO Rep. 17, 739–752 (2016).

67. M. Tuson, M. He, K. V. Anderson, Protein kinase A acts at the basal body of the primary cilium to prevent Gli2 activation and ventralization of the mouse neural tube. Development 138, 4921–4930 (2011).

68. M. Hammerschmidt, M. J. Bitgood, A. P. McMahon, Protein kinase A is a common negative regulator of Hedgehog signaling in the vertebrate embryo. Genes Dev. 10, 647–658 (1996).

69. P. Niewiadomski, J. H. Kong, R. Ahrends, Y. Ma, E. W. Humke, S. Khan, M. N. Teruel, B. G. Novitch, R. Rohatgi, Gli protein activity is controlled by multisite phosphorylation in vertebrate Hedgehog signaling. Cell Rep. 6, 168–181 (2014).

70. P. Niewiadomski, R. Rohatgi, “Measuring Expression Levels of Endogenous Gli Genes by Immunoblotting and Real-Time PCR” in *Hedgehog Signaling Protocols*, N. A. Riobo, Ed. (Springer, New York, NY, 2015; 10.1007/978-1-4939-2772-2_8), pp. 81–92.

71. E. W. Humke, K. V. Dorn, L. Milenkovic, M. P. Scott, R. Rohatgi, The output of Hedgehog signaling is controlled by the dynamic association between Suppressor of Fused and the Gli proteins. Genes Dev. 24, 670–682 (2010).

72. B. Wang, Y. Li, Evidence for the direct involvement of gTrCP in Gli3 protein processing. Proc. Natl. Acad. Sci. U. S. A. 103, 33–38 (2006).

73. C. D. Arveseth, J. T. Happ, D. S. Hedeen, J.-F. Zhu, J. L. Capener, D. Klatt Shaw, I. Deshpande, J. Liang, J. Xu, S. L. Stubben, I. B. Nelson, M. F. Walker, K. Kawakami, A. Inoue, N. J. Krogan, D. J. Grunwald, R. Hüttenhain, A. Manglik, B. R. Myers, Smoothened transduces Hedgehog signals via activity-dependent sequestration of PKA catalytic subunits. PLoS Biol. 19, e3001191 (2021).

74. A. Salic, E. Lee, L. Mayer, M. W. Kirschner, Control of g-Catenin Stability: Reconstitution of the Cytoplasmic Steps of the Wnt Pathway in Xenopus Egg Extracts. Mol. Cell 5, 523–532 (2000).

75. B. Bax, P. S. Carter, C. Lewis, A. R. Guy, A. Bridges, R. Tanner, G. Pettman, C. Mannix, A. A. Culbert, M. J. B. Brown, D. G. Smith, A. D. Reith, The Structure of Phosphorylated GSK-3g Complexed with a Peptide, FRATtide, that Inhibits g-Catenin Phosphorylation. Structure 9, 1143–1152 (2001).

76. H.-Y. Chou, S.-L. Howng, T.-S. Cheng, Y.-L. Hsiao, A.-S. Lieu, J.-K. Loh, S.-L. Hwang, C.-C. Lin, C.-M. Hsu, C. Wang, C.-I. Lee, P.-J. Lu, C.-K. Chou, C.-Y. Huang, Y.-R. Hong, GSKIP Is Homologous to the Axin GSK3g Interaction Domain and Functions as a Negative Regulator of GSK3g. Biochemistry 45, 11379–11389 (2006).

77. F. Zhang, C. J. Phiel, L. Spece, N. Gurvich, P. S. Klein, Inhibitory phosphorylation of glycogen synthase kinase-3 (GSK-3) in response to lithium. Evidence for autoregulation of GSK-3. F. Biol. Chem. 278, 33067–33077 (2003).

78. D. Kalderon, Similarities between the Hedgehog and Wnt signaling pathways. Trends Cell Biol. 12, 523–531 (2002).

79. C. B. Bai, D. Stephen, A. L. Joyner, All mouse ventral spinal cord patterning by hedgehog is Gli dependent and involves an activator function of Gli3. Dev. Cell 6, 103–115 (2004).

80. Q. Lei, A. K. Zelman, E. Kuang, S. Li, M. P. Matise, Transduction of graded Hedgehog signaling by a combination of Gli2 and Gli3 activator functions in the developing spinal cord. Development 131, 3593–3604 (2004).

81. G. V. Pusapati, J. H. Kong, B. B. Patel, M. Gouti, A. Sagner, R. Sircar, G. Luchetti, P. W. Ingham, J. Briscoe, R. Rohatgi, G protein-coupled receptors control the sensitivity of cells to the morphogen Sonic Hedgehog. Sci. Signal. 11, eaao5749 (2018).

82. J. Dembowy, H. A. Adissu, J. C. Liu, E. Zacksenhaus, J. R. Woodgett, Effect of glycogen synthase kinase-3 inactivation on mouse mammary gland development and oncogenesis. Oncogene 34, 3514–3526 (2015).

83. W.-Y. Kim, X. Wang, Y. Wu, B. W. Doble, S. Patel, J. R. Woodgett, W. D. Snider, GSK-3 is a master regulator of neural progenitor homeostasis. Nat. Neurosci. 12, 1390–1397 (2009).

84. W. Wong, J. D. Scott, AKAP signalling complexes: focal points in space and time. Nat. Rev. Mol. Cell Biol. 5, 959–970 (2004).

85. H. J. Schaeffer, M. J. Weber, Mitogen-activated protein kinases: specific messages from ubiquitous messengers. Mol. Cell. Biol. 19, 2435–2444 (1999).

86. H. McNeill, J. R. Woodgett, When pathways collide: collaboration and connivance among signalling proteins in development. Nat. Rev. Mol. Cell Biol. 11, 404–413 (2010).

87. S. K. Hanks, T. Hunter, Protein kinases 6. The eukaryotic protein kinase superfamily: kinase (catalytic) domain structure and classification. FASEB F. 9, 576–596 (1995).

88. T. Hunter, The genesis of tyrosine phosphorylation. Cold Spring Harb. Perspect. Biol. 6, a020644 (2014).

89. G. Manning, D. B. Whyte, R. Martinez, T. Hunter, S. Sudarsanam, The protein kinase complement of the human genome. Science 298, 1912–1934 (2002).

90. J. M. Kyriakis, The integration of signaling by multiprotein complexes containing Raf kinases. Biochim. Biophys. Acta 1773, 1238–1247 (2007).

91. H. E. Klumpe, J. Garcia-Ojalvo, M. B. Elowitz, Y. E. Antebi, The computational capabilities of many-to-many protein interaction networks. Cell Syst. 14, 430–446 (2023).

92. M. Pelullo, S. Zema, F. Nardozza, S. Checquolo, I. Screpanti, D. Bellavia, Wnt, Notch, and TGF-g Pathways Impinge on Hedgehog Signaling Complexity: An Open Window on Cancer. Front. Genet. 10 (2019).

93. X. Meng, R. Poon, X. Zhang, A. Cheah, Q. Ding, C. Hui, B. Alman, Suppressor of Fused Negatively Regulates g-Catenin Signaling. *F*. Biol. Chem. 276, 40113–40119 (2001).

94. J. Zinke, F. T. Schneider, P. N. Harter, S. Thom, N. Ziegler, R. Toftgård, K. H. Plate, S. Liebner, g-Catenin-Gli1 interaction regulates proliferation and tumor growth in medulloblastoma. Mol. Cancer 14, 17 (2015).

95. R. Alvarez-Medina, J. Cayuso, T. Okubo, S. Takada, E. Martí, Wnt canonical pathway restricts graded Shh/Gli patterning activity through the regulation of Gli3 expression. Development 135, 237–247 (2008).

96. R. Nusse, Wnts and Hedgehogs: lipid-modified proteins and similarities in signaling mechanisms at the cell surface. Development 130, 5297–5305 (2003).

97. A. Parchure, N. Vyas, S. Mayor, Wnt and Hedgehog: Secretion of Lipid-Modified Morphogens. Trends Cell Biol. 28, 157–170 (2018).

98. B. R. Myers, J. G. Zalatan, D. M. Virshup, Convergent mechanisms in Wnt and Hedgehog signaling. Sci. Signal. 19, eadz5029 (2026).

99. S. Cao, S. F. Garcia, H. Shi, E. I. James, Y. Kito, H. Shi, H. Mao, S. Kaisari, G. Rona, S. Deng, H. V. Goldberg, J. Ponce, B. Ueberheide, L. Lignitto, M. Guttman, M. Pagano, N. Zheng, Recognition of BACH1 quaternary structure degrons by two F-box proteins under oxidative stress. Cell 187, 7568–7584.e22 (2024).

100. M. J. Watson, R. Harkewicz, E. A. Hodge, C. Vorauer, J. Palmer, K. K. Lee, M. Guttman, Simple Platform for Automating Decoupled LC–MS Analysis of Hydrogen/Deuterium Exchange Samples. F. Am. Soc. Mass Spectrom. 32, 597–600 (2021).

101. T. S. Hageman, D. D. Weis, Reliable Identification of Significant Differences in Differential Hydrogen Exchange-Mass Spectrometry Measurements Using a Hybrid Significance Testing Approach. Anal. Chem. 91, 8008–8016 (2019).

102. K. A. Matreyek, J. J. Stephany, M. A. Chiasson, N. Hasle, D. M. Fowler, An improved platform for functional assessment of large protein libraries in mammalian cells. Nucleic Acids Res. 48, e1 (2020).

103. M. T. Veeman, D. C. Slusarski, A. Kaykas, S. H. Louie, R. T. Moon, Zebrafish Prickle, a Modulator of Noncanonical Wnt/Fz Signaling, Regulates Gastrulation Movements. Curr. Biol. 13, 680–685 (2003).

104. J. J. Simon, D. M. Fowler, D. J. Maly, Multiplexed profiling of intracellular protein abundance, activity, interactions and druggability with LABEL-seq. Nat. Methods 21, 2094–2106 (2024).

105. A. T. Kong, F. V. Leprevost, D. M. Avtonomov, D. Mellacheruvu, A. I. Nesvizhskii, MSFragger: ultrafast and comprehensive peptide identification in mass spectrometry–based proteomics. Nat. Methods 14, 513–520 (2017).

106. V. Demichev, C. B. Messner, S. I. Vernardis, K. S. Lilley, M. Ralser, DIA-NN: neural networks and interference correction enable deep proteome coverage in high throughput. Nat. Methods 17, 41–44 (2020).

107. M. Good, G. Tang, J. Singleton, A. Reményi, W. A. Lim, The Ste5 Scaffold Directs Mating Signaling by Catalytically Unlocking the Fus3 MAP Kinase for Activation. Cell 136, 1085–1097 (2009).

