## Supplementary Information for "Competing scaffold proteins direct the shared kinase GSK3 to alternative developmental signaling outputs"


Noel Jameson *et al.*


This PDF file includes:

- Supplemental discussion
- Figures S1 to S15
- Tables S1 to S3

Other Supplementary material for this manuscript includes:

- Complete figure data spreadsheet S1
- GSK3 HDXMS peptide deuterium uptake datafile S2
- TurboID interactome labeling DIANN datafile S3
- TurboID overenriched proteins GO-annotations datafile S4
- BindScore .ipynb file S5

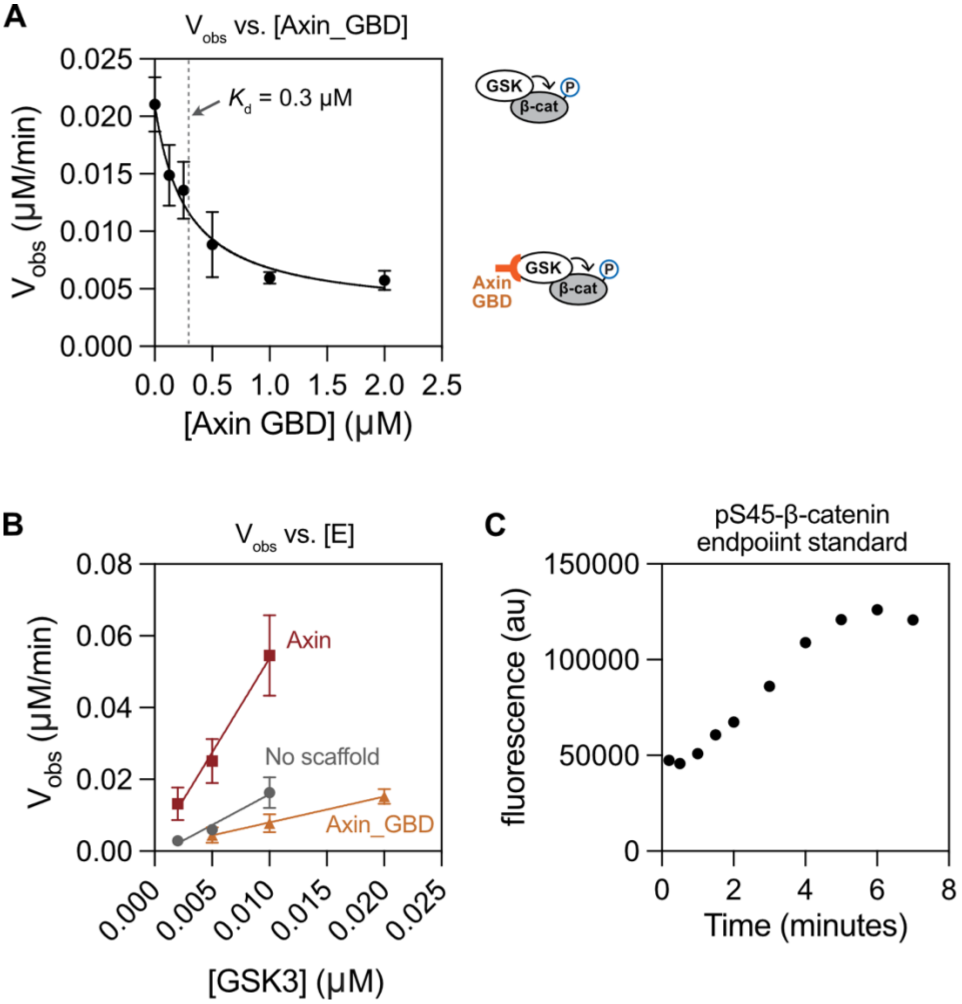


**Figure S1. Characterization of the GSK3β reaction with β-catenin in the presence of Axin_GBD.** (A) Plot of $V_{obs}$ vs [Axin_GBD] at 20 nM β-catenin and 5 nM GSK3β. The curve is fit to a kinetic scheme with two enzymatic species, free GSK3 and GSK3•Axin_GBD (see Methods). The fitted $K_d$ for Axin_GBD binding to GSK3 is 0.28 ± 0.08 µM. (B) Plots of $V_{obs}$ vs. [GSK3β] with 50 nM β-catenin in the presence and absence of either 500 nM Axin or Axin_GBD. $V_{obs}$ scaled linearly with the concentration of GSK3 over the measured range from 0.0025 to 0.02 µM. (C) Time course for phosphorylation of an endpoint standard for pS45–β-catenin reacted to completion with GSK3. Reaction conditions are 50 nM pS45–β-catenin, 100 nM GSK-3β, and 200 µM ATP at 25°C. In (A) and (B), values are mean ± SD for N = 3 independent reactions.

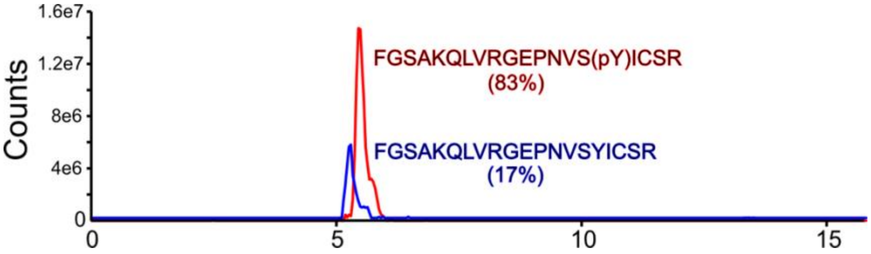


**Figure S2. Purified GSK3 is phosphorylated on Tyr216.** Extracted ion chromatograms of GSK3 peptide 201-220, which is the predominant Nep2-cleaved peptide covering Tyr216, in the tyrosine phosphorylated form (red) and non-phosphorylated form (blue). The integrated peak areas indicate approximately 83% phosphorylation at Tyr216.

**Overlapping peptides detected by HDX-MS**

### Axin binding surface

contacts underlined

```
219                                                                               303
SRYYRAPELIFGATDYTSSIDVWSAGCVLAELLLGQPIFPGDSGVDQLVEIIKVLGTPTREQIREMNPNYTEFKFPQIKAHPWTK
                       αF helix

SRYYRAPEL
SRYYRAPELIFGATD
  YYRAPEL
  YYRAPELIF
  YYRAPELIFGATD
  YYRAPELIFGATDYTSSID
   YRAPELIFGATD
                             AELLLGQPIFPGDSGVDQL
                             AELLLGQPIFPGDSGVDQLVE
                             AELLLGQPIFPGDSGVDQLVEIIK
                                LLGQPIFPGDSGVDQL
                                LLGQPIFPGDSGVDQLVE
                                LLGQPIFPGDSGVDQLVEIIK
                                 LGQPIFPGDSGVDQL
                                 LGQPIFPGDSGVDQLVE
                                 LGQPIFPGDSGVDQLVEIIK
                                 LGQPIFPGDSGVDQLVEIIKVL
                                                VEIIK
                                                VEIIKVLGTPTREQIR
                                                VEIIKVLGTPTREQIREMNPNYTEFKFPQIK
                                                  IIKVLGTPTREQIR
                                                     VLGTPTREQIR
                                                     VLGTPTREQIREMNPNYTEFKFPQIK
                                                                        FKFPQIK
                                                                               AHPWTK
```

### Active Site

catalytic residues (D181, K183), $Mg^{2+}$ coordination (N186), phosphopriming pocket (R180), and activation loop (phosphoY216) underlined

```
170                                                221
AYIHSFGICHRDIKPQNLLLDPDTAVLKLCDFGSAKQLVRGEPNVSY*ICSRY

AYIHSFGICHRDIK
AYIHSFGICHRDIKPQNL
AYIHSFGICHRDIKPQNLLLDPDTAVL
AYIHSFGICHRDIKPQNLLLDPDTAVLK
AYIHSFGICHRDIKPQNLLLDPDTAVLKL
AYIHSFGICHRDIKPQNLLLDPDTAVLKLCD
AYIHSFGICHRDIKPQNLLLDPDTAVLKLCD
  IHSFGICHRDIKPQNL
  IHSFGICHRDIKPQNLLLDPDTAVLKLCD
    SFGICHRDIKPQNL
      GICHRDIKPQNL
                  LLDPDTAVLKL
                           KLCDFGSAKQLVRGEPNVSY*ICSR
                             CDFGSAKQLVRGEPNVSY*ICSR
                              DFGSAKQLVRGEPNVSY*ICSR
                               FGSAKQLVRGEPNVSY*ICSR
                                    QLVRGEPNVSY*IC
                                    QLVRGEPNVSY*ICSR
```

*Continued on next page*

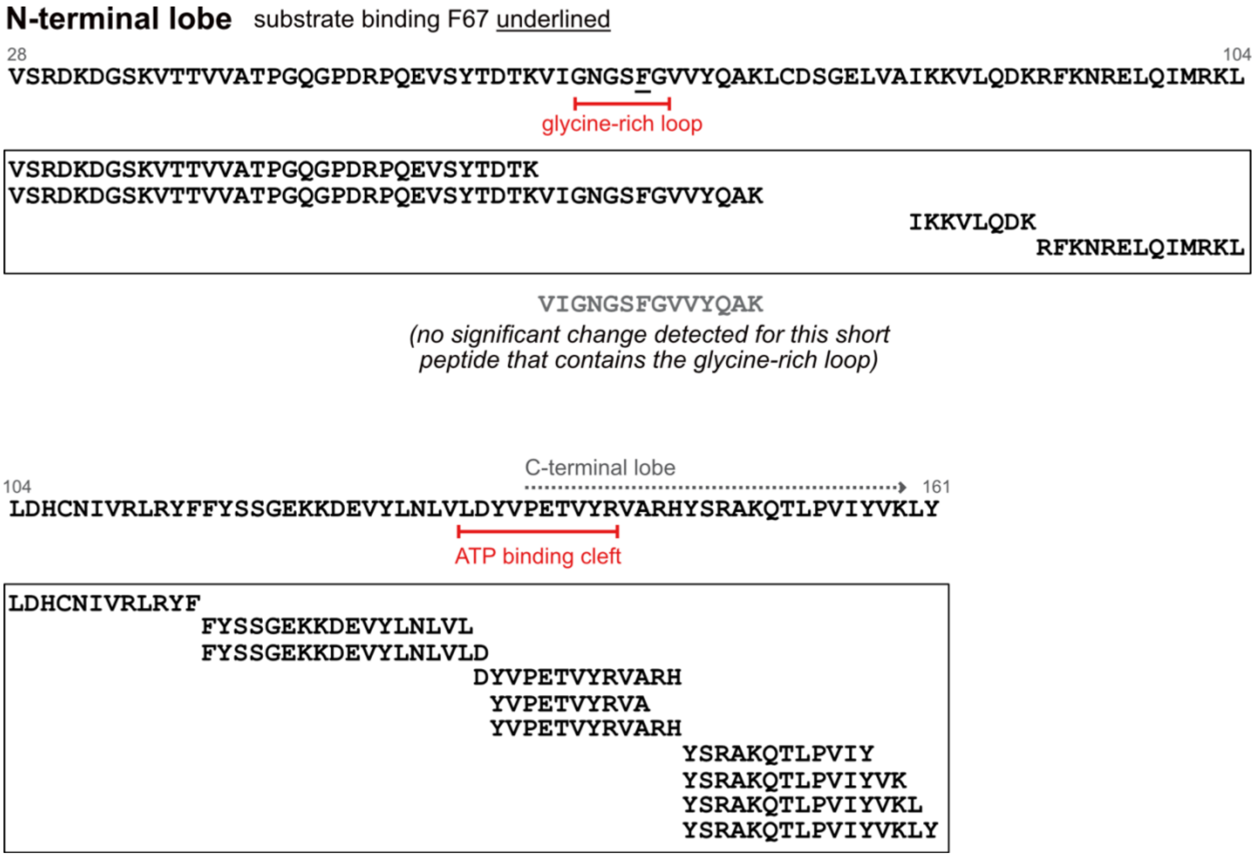



**Figure S3. Peptides with statistically significant changes in deuterium uptake in HDX-MS analysis.** Boxes list peptides where Axin_GBD binding produced statistically significant changes in deuterium uptake, based on the hybrid significance criteria (see Methods). Annotated sequences from corresponding regions in GSK3 are shown above the boxes (the Axin binding surface, the active site, and the N-terminal lobe). Axin binding surface contacts were defined as any residues within 5 Å of $Axin_{383-407}$ (PDB 8VMG (*33*)); active site residues were been identified by comparisons of kinase crystal structures (*31*).

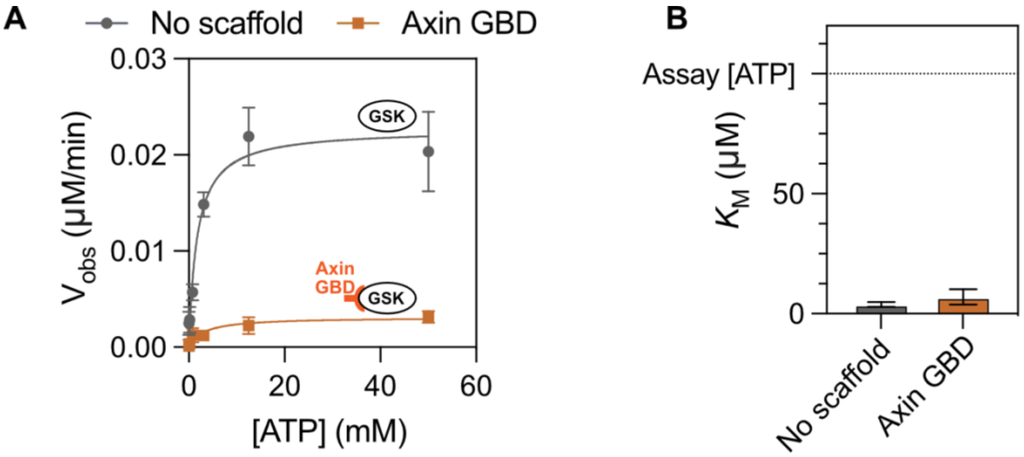


**Figure S4. Characterization of the ATP steady-state kinetic parameters of the GSK3β reaction with β-catenin in the presence of Axin_GBD.** (A) Michaelis-Menten plots of $V_{obs}$ vs [ATP] for the reaction between 5 nM GSK3β and 50 nM β-catenin in the presence and absence of 500 nM Axin_GBD. Values are means ± SD of three distinct biological replicates. (B) Plot of ATP $K_M$ values for the reaction between GSK3β and β-catenin in the presence and absence of 500 nM Axin_GBD. Values are mean ± SD for N = 3 independent reactions. The fitted ATP $K_M$ values are 3.9 ± 1.0 mM and 7.0 ± 3.2 mM in the absence and presence of Axin_GBD, respectively. The ATP concentration used in all other quantitative kinetic assays is 100 mM (denoted with a horizontal dotted line), well above the observed $K_M$ values.

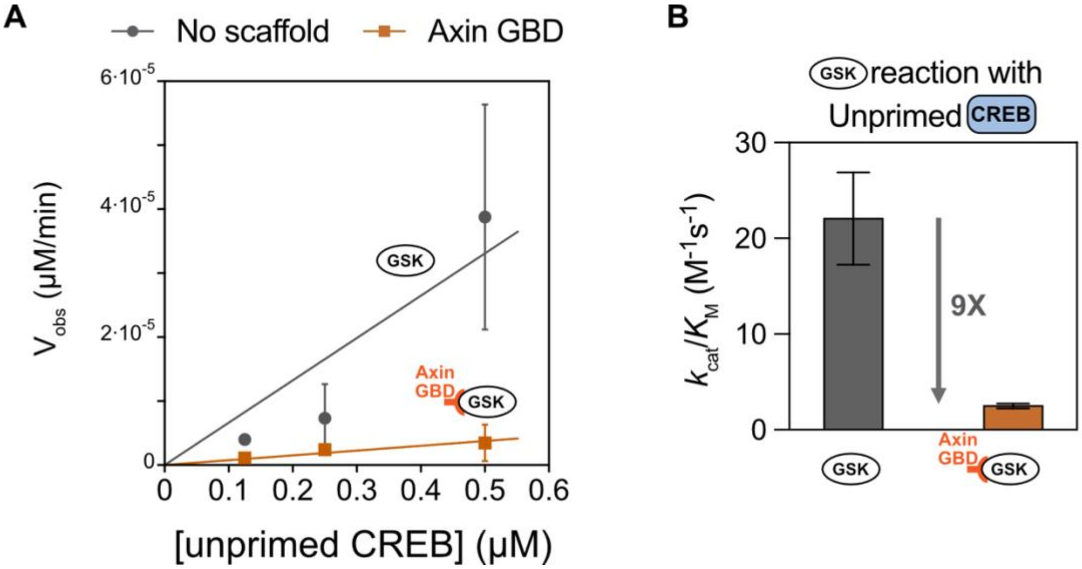


**Figure S5. Characterization of the steady-state kinetic parameters of the GSK3β reaction with unprimed CREB peptide in the presence and absence of Axin_GBD.** (A) Plots of $V_{obs}$ vs [unprimed CREB] for the reaction between GSK3 and unprimed CREB peptide ($CREB_{127-135}$) in the presence and absence of 500 nM Axin_GBD. Reactions were performed with 100, 250, or 500 nM CREB peptide and 50 nM GSK3β, with N = 3 independent reaction at each [CREB peptide]. There is no detectable saturation and only $k_{cat}/K_M$ can be determined. (B) Comparison of $k_{cat}/K_M$ values for reactions between GSK3 and unprimed CREB peptide in the presence and absence of Axin_GBD. $k_{cat}/K_M$ values were calculated as the slope of linear fits to a plot of $V_{obs}$ vs. [CREB peptide]. Error bars are the standard error from the linear fit (Table 1).

If Axin perturbs the GSK3 priming pocket, we expect Axin binding to disrupt interactions with primed substrates but have smaller effects with unprimed substrates. For the reaction of unprimed CREB with GSK3, Axin produced a ~9-fold decrease in $k_{cat}/K_M$, which is ~2-fold smaller than the ~20-fold effect previously observed with phosphoprimed CREB peptide ($pS133\text{-}CREB_{127-135}$) (*13*).

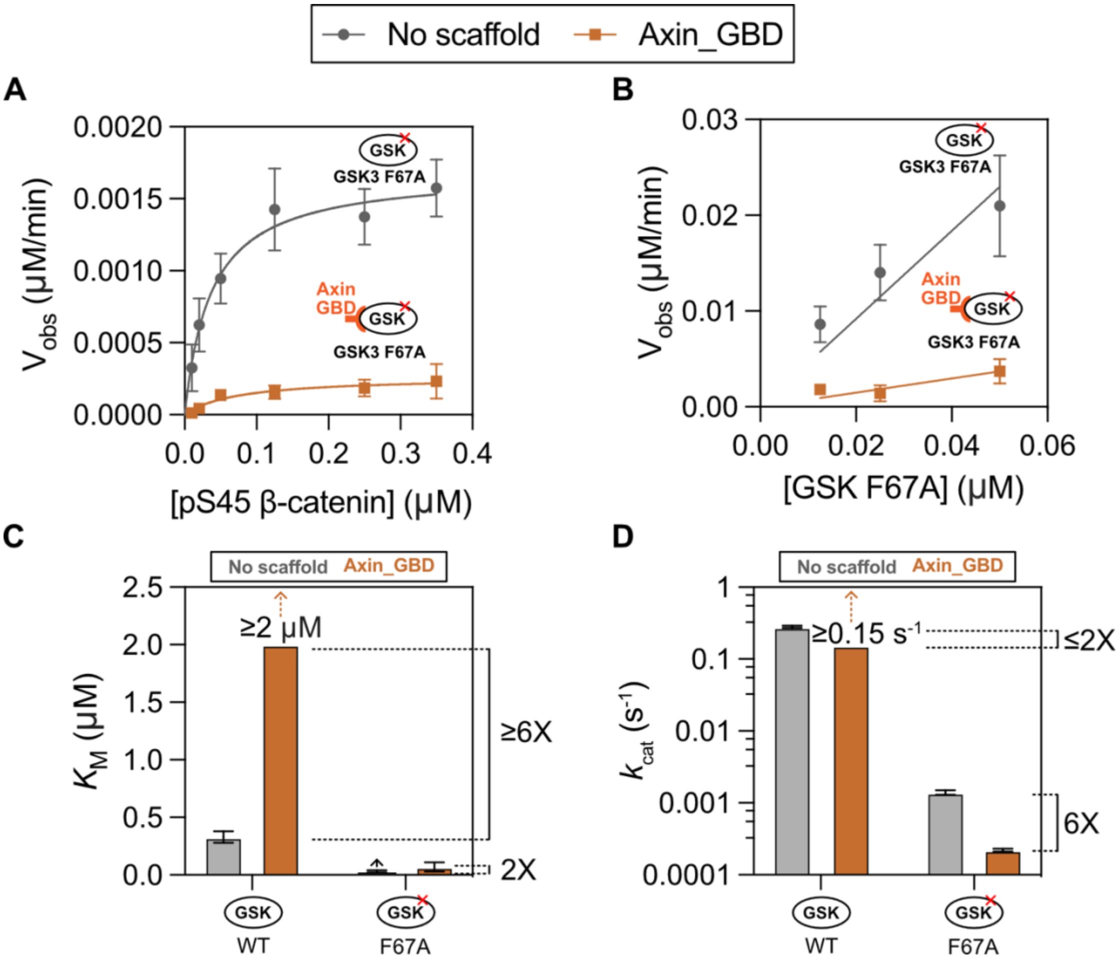


**Figure S6. Characterization of the F67A GSK3β reaction with β-catenin in the presence and absence of Axin_GBD.** (A) Michaelis-Menten plots of $V_{obs}$ vs [pS45 β-catenin] for reactions with 20 nM F67A GSK3β in the presence and absence of 500 nM Axin_GBD. The curve is fit to a Michelis-Menten kinetic scheme. (B) Plots of $V_{obs}$ versus the concentration of F67A GSK3β with 50 nM β-catenin in the presence and absence of 500 nM Axin_GBD. (C) Comparison of $K_M$ values for wt and F67A GSK3β in the presence and absence of 500 nM Axin_GBD. (D) Comparison of $k_{cat}$ values for wt and F67A GSK3β in the presence and absence of 500 nM Axin_GBD. For (A) and (B), values are mean ± SD for N = 3 independent reactions. Values in (C) and (D) are fitted kinetic parameters (see Table 1).

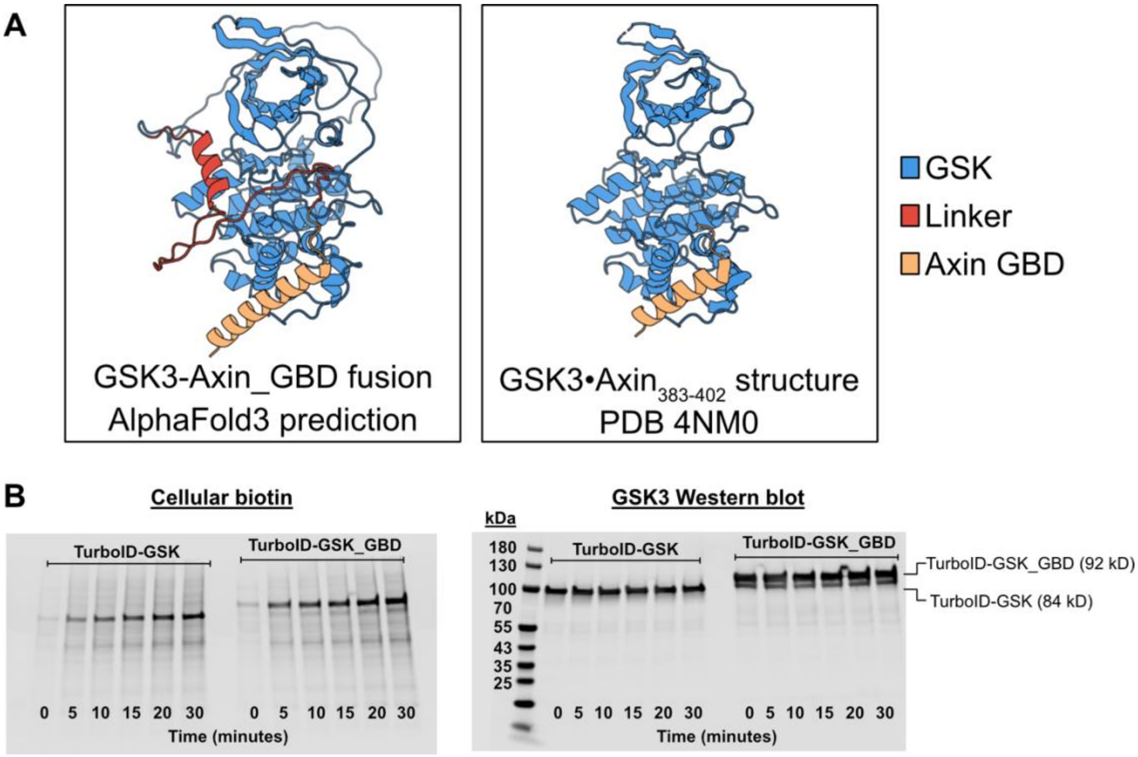


**Figure S7. TurboID GSK3•AxinGBD complex design and cell line characterization.** (A) AlphaFold3 predicted structure of GSK3-Axin_GBD fusion protein (left) and GSK3•Axin$_{383-402}$ complex (right, PDB 4NM0 (*15*)). (B) Analysis of cellular lysate isolated at varying timepoints after introduction of 200 µM biotin. Left gel: Biotinylation of cellular components was detected using fluorescent-labeled streptavidin. Right gel: Western blot for GSK3β to validate over-expression of the TurboID constructs.

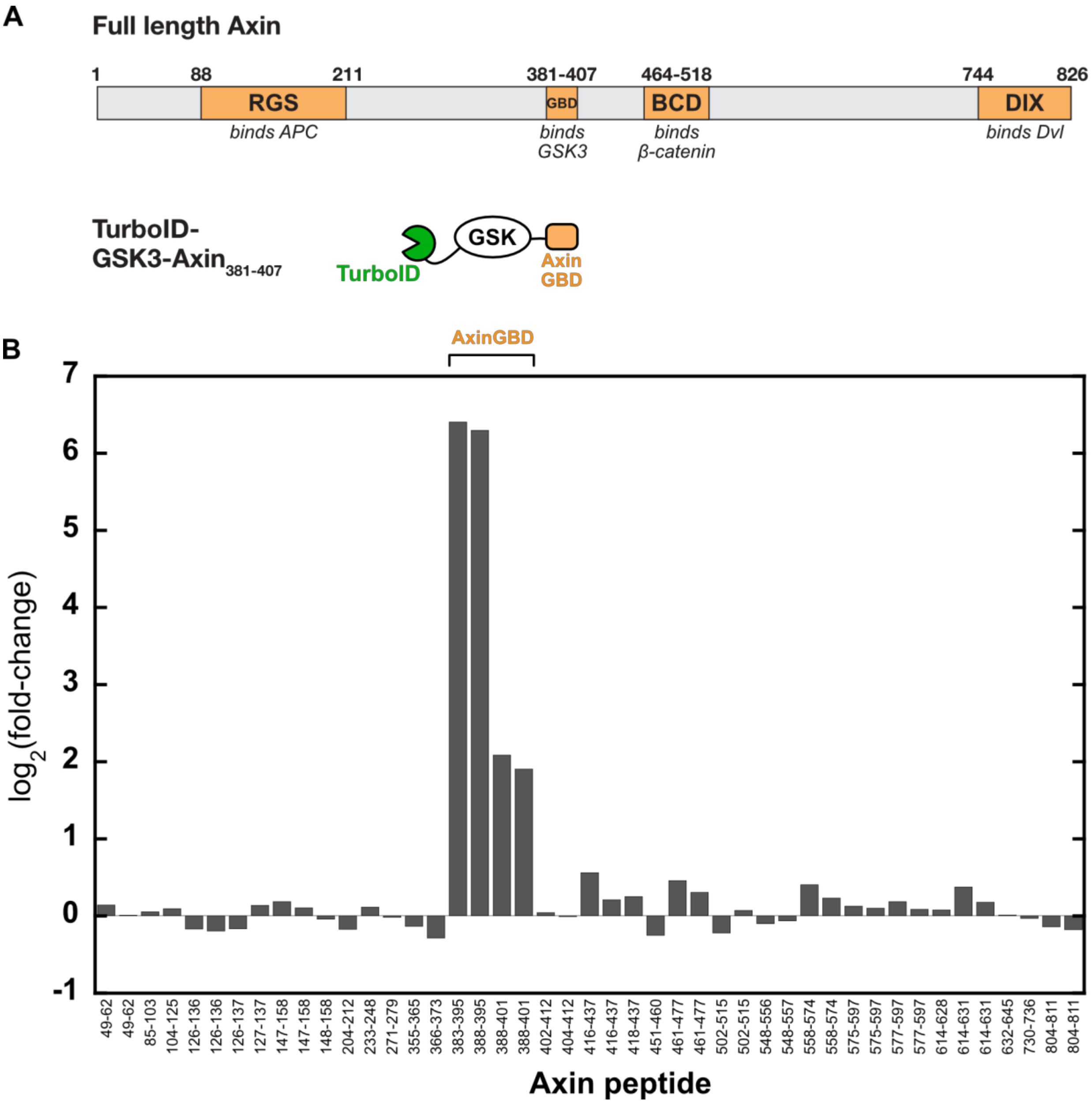



**Figure S8. Over-enriched Axin peptides detected in the TurboID experiment are derived from the TurboID_GSK3_AxinGBD construct.** (A) Schematic of full length Axin and the TurboID_GSK3_AxinGBD construct. The AxinGBD includes Axin residues 381-407. (B) Plot of $\log_2$(fold-change) values for Axin peptides detected in the TurboID experiment. The over-enriched Axin peptides ($\log_2$(fold-change) > 0.5) correspond to the AxinGBD and are contained within residues 381-407. No other Axin peptides exhibited statistically significant over- or under-enrichment ($|\log_2(\text{fold-change})| > 0.5$ and $-\log_{10}(\text{p-value}) \geq 2$) (Supplemental file S1).

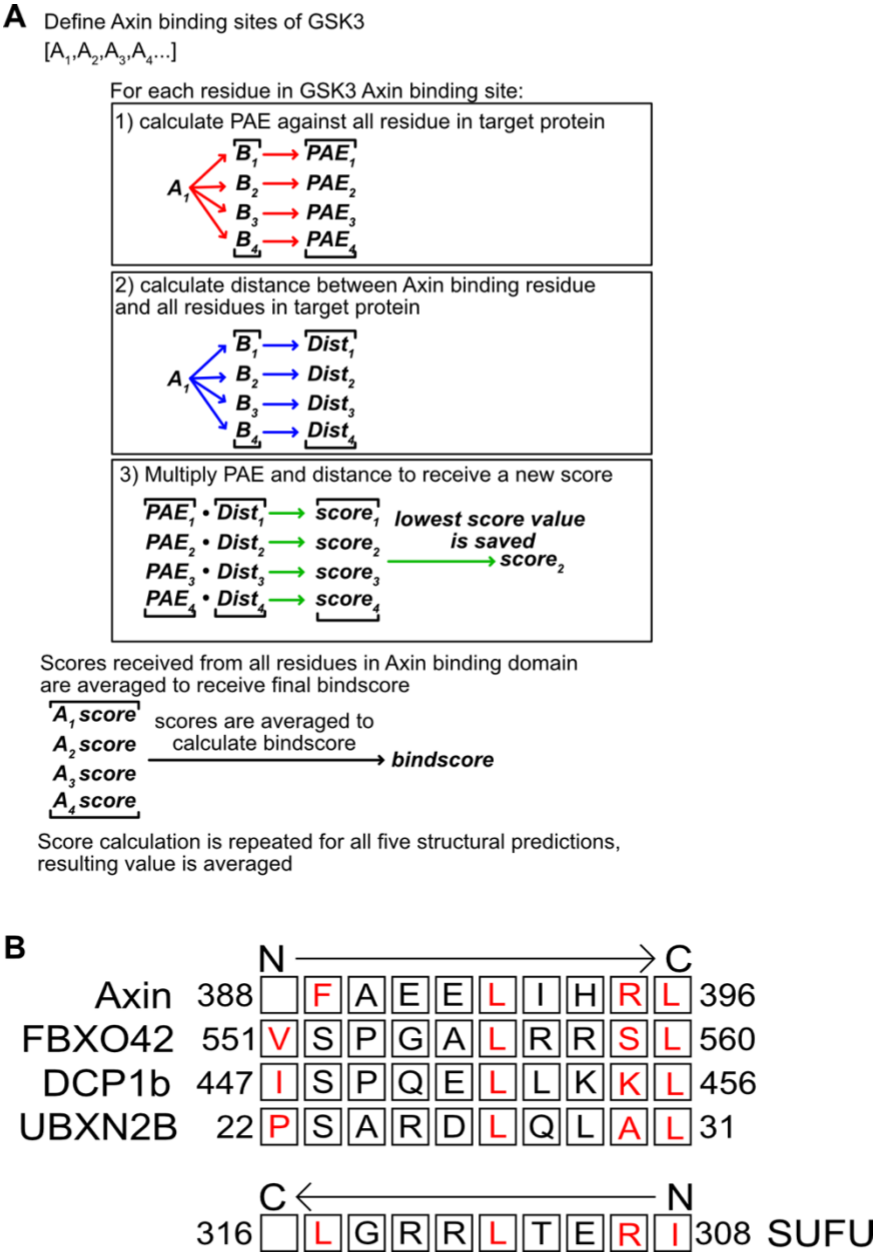


**Figure S9. BindScore calculations find Axin-like GSK3 binding proteins.** (A) Protocol outlining the method used to calculate the BindScore value between a target protein and GSK3β. The code that calculates a final BindScore has been made available with the supplementary files. (B) sequence conservation of the GSK3 binding domains for four verified binding partners. Residues that make direct contact with GSK3 are highlighted in red. Note that SUFU aligns in the opposite orientation from all other proteins (*15*).

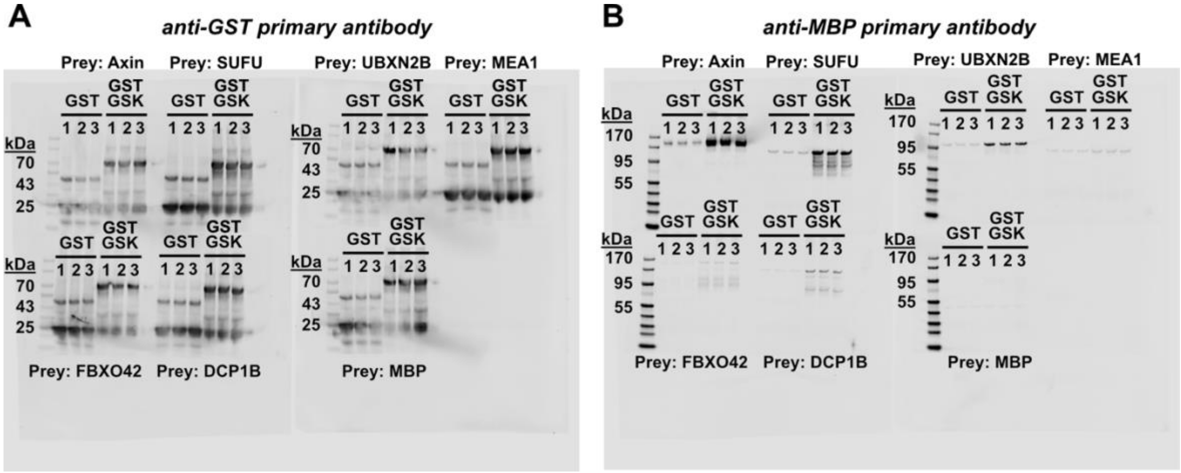


**Figure S10. Western blots for GST pulldowns using purified potential scaffold proteins.** (A) Western blot with fluorescence channel detecting GST affinity tag used as bait for pulldown in triplicate. Bait indicated as either GST or GST GSK3 for all samples. (B) Western blot with fluorescence channel detecting MBP tagged purified prey proteins. Prey proteins are indicated in each lane in triplicate, with the bait protein indicated above the band of interest.

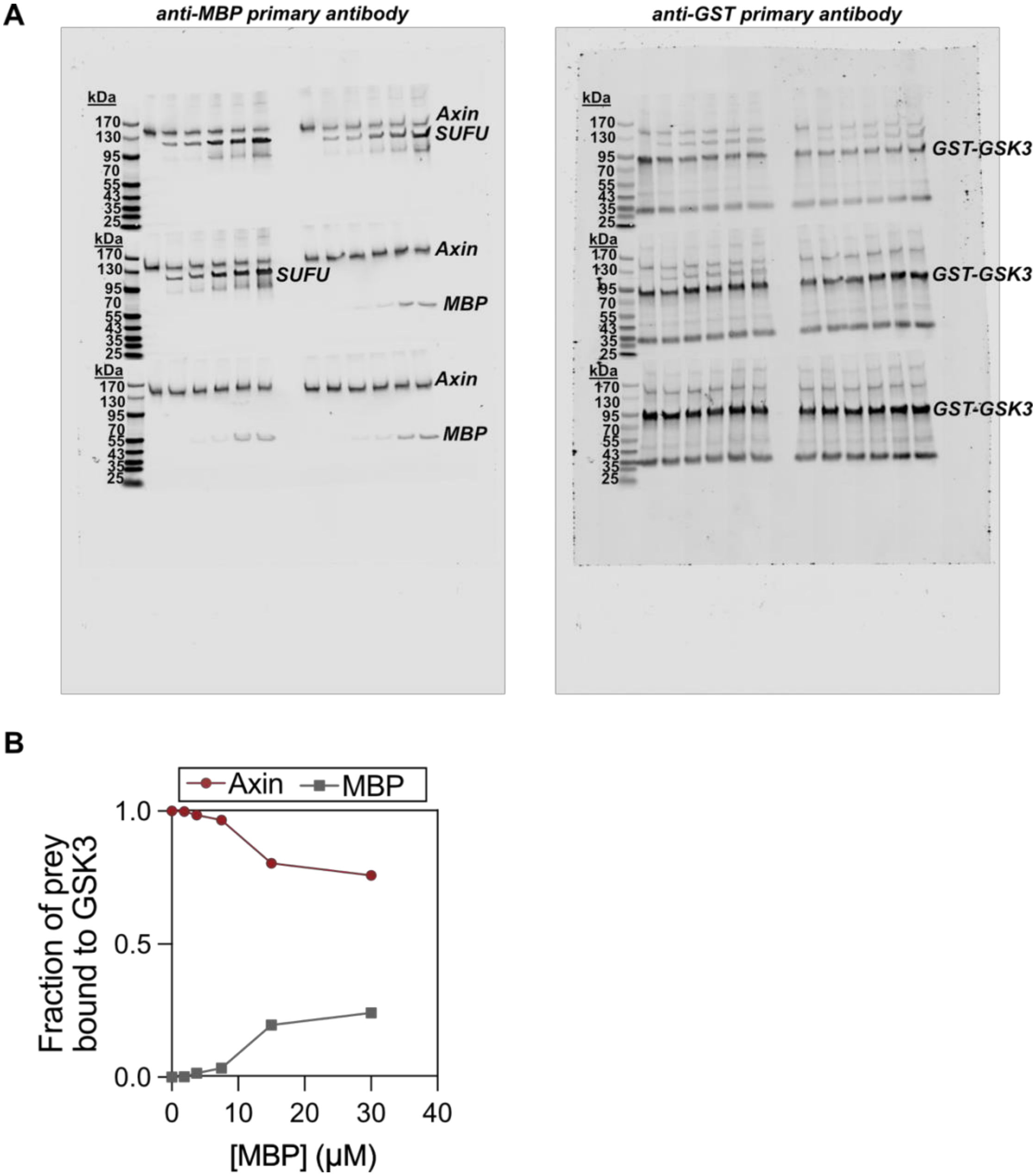



**Figure S11. *In vitro* competitive pulldowns to GST-GSK3.** (A) Western blot images for data quantified in Figure 6B: competitive *in vitro* pulldowns with GST-GSK3 bait, a fixed concentration of prey MBP_Axin, and increasing concentrations of either MBP_SUFU or free MBP (negative control). All pulldowns were performed in triplicate. 500 nM of Axin and GST-GSK3 were used in all assays. Left blot: fluorescence channel detecting MBP affinity tag on prey proteins MBP_Axin, MBP_SUFU, and free MBP. Right blot: fluorescence channel detecting GST-GSK3 bait protein. (B) Plot of the Fraction of prey bound to GSK3 for MBP_Axin free MBP as a function of increasing free MBP concentration (compare to increasing MBP_SUFU in Figure 6B). Values are mean ± SD for N=3 independent replicates.

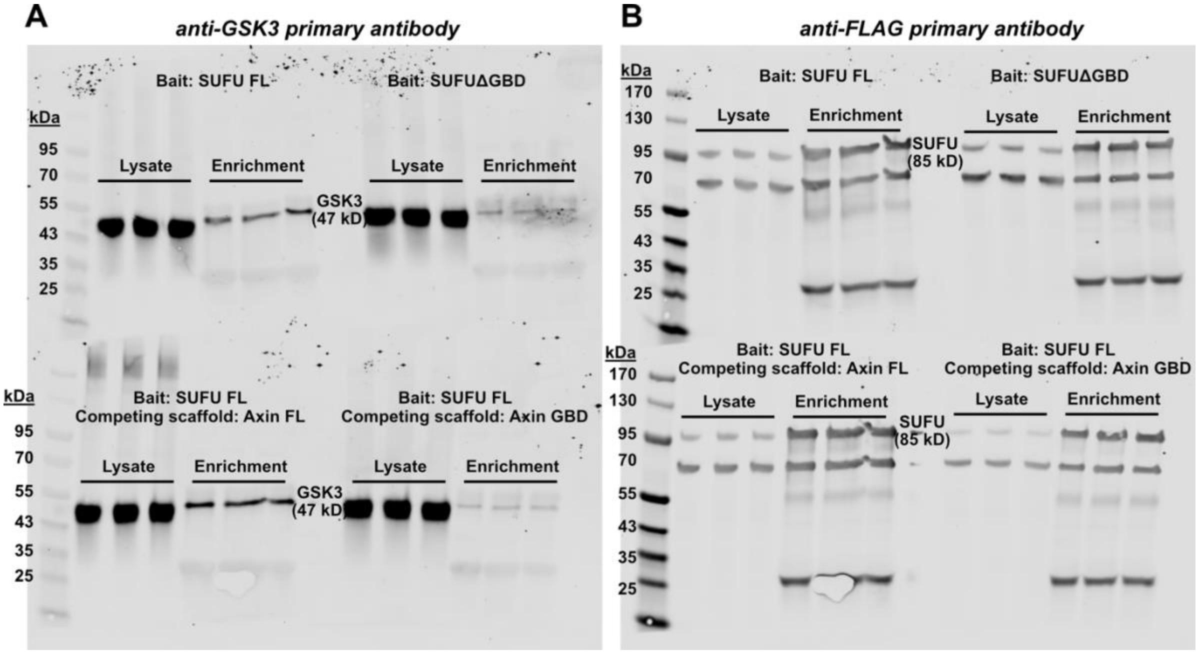


**Figure S12. Western blots for FLAG pulldowns of SUFU from HEK293 lysate.** Western blots of both cellular lysate and post-FLAG enrichment samples in triplicate. (A) fluorescence channel detecting endogenous GSK3 in both lysate and post-FLAG enrichment samples from cellular lysate overexpressing SUFU or SUFUΔGBD with co-expression of either Axin_FL or Axin_GBD competing scaffolds. (B) Fluorescence channel detecting FLAG tagged bait proteins in both cellular lysate and post-FLAG enrichment samples in triplicate.

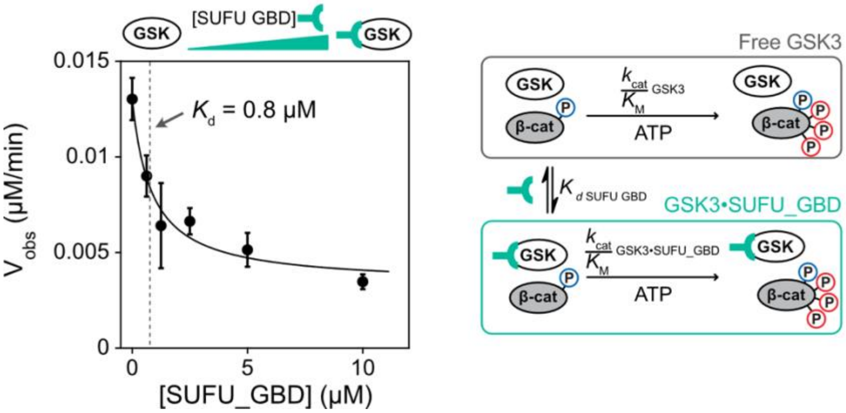


**Figure S13. Characterization of the GSK3β reaction with β-catenin in the presence of SUFU GBD.** Plot of $V_{obs}$ vs the concentration of SUFU_GBD and corresponding kinetic scheme. Reactions were conducted with 5 nM GSK3β, 20 nM β-catenin, and varying amounts of SUFU_GBD. The curve is fit to a kinetic model with two enzymatic species, free GSK3 and GSK3•SUFU_GBD (see Methods). See Table S1 for fitted $K_d$. Values are mean ± SD for N = 3 independent reactions.

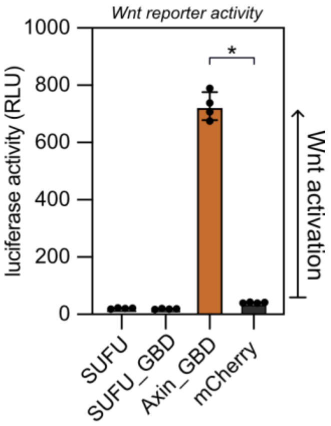


**Figure S14. Wnt transcriptional reporter assay in HEK293T cells.** Luciferase activity of the β-catenin activity reporter cell line (BAR luciferase HEK293T) with overexpressed proteins (SUFU, SUFU_GBD, Axin_GBD, or mCherry). Values are mean ± SD for $N = 4$ independent experiments (one-way ANOVA, P-value $< 0.0001$. Dunnett’s post-hoc comparison against mCherry transfection group, adjusted P-values: SUFU: 0.5339, SUFU_GBD: 0.4637, Axin_GBD $< 0.0001$).

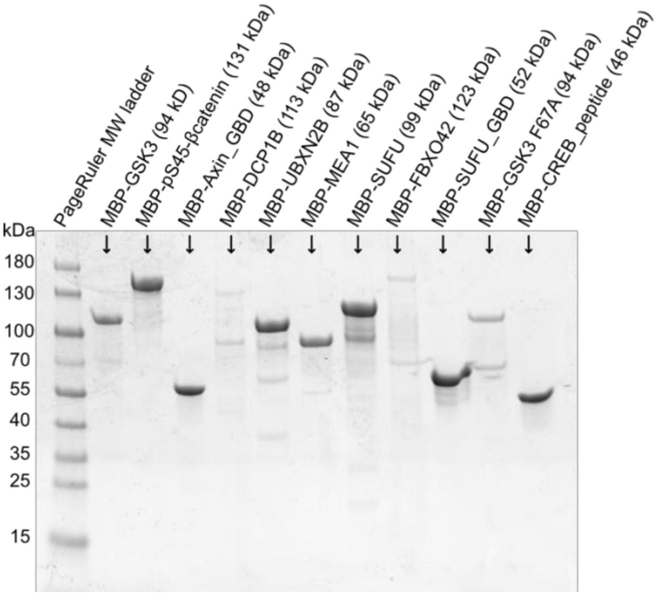


**Figure S15. Characterization of purified proteins used in quantitative pulldowns and kinetic analysis.** Coomassie stained SDS PAGE of the proteins used in this work. Proteins were purified using both an N-terminal MBP tag and a C-terminal HISX6 tag.

**Table S1.** Binding constants for scaffold proteins interacting with GSK3β

| **Scaffold** | $K_d$ (nM) | Source |
| --- | --- | --- |
| Axin (full length) | 7.5 ± 0.09 | Ref (*13*) |
| Axin_GBD | 280 ± 78 μM | Figure S1 |
| SUFU_GBD | 849 ± 340 μM | Figure S13 |

**Table S2.** Plasmids for recombinant protein expression in bacteria, related to Methods

| Plasmid | Protein[a] | Expressed Protein | Vector[b] | Source |
| --- | --- | --- | --- | --- |
| pMG024[c] | GSK3β<br>Lambda phosphatase (λPPase) | MBP-GSK3β-HA-His<br>GST_λPPase | pMBP-MG | (Gavagan et al. 2023) (*24*) |
| pNJ042 | GSK3β F67A<br>Lambda phosphatase (λPPase) | MBP-GSK3β F67A-HA-His<br>GST_λPPase | pMBP-MG | This study |
| pMG033 | GSK3β | GST- GSK3β -HA-His | pETARA | (Gavagan et al. 2020) (*13*) |
| pEF073 | Axin | MBP-Axin-His | pMBP-MG | (Gavagan et al. 2020) (*13*) |
| pMG023 | $Axin_{384-518}$ | MBP-$Axin_{384-518}$-His | pMBP-MG | (Gavagan et al. 2020) (*13*) |
| pMG051 | β-catenin<br>CK1α | MBP-β-catenin-His<br>GST-CK1α | pMBP-MG | (Gavagan et al. 2020) (*13*) |
| pEF086 | $CREB_{127-135}$ | MBP-$CREB_{127-135}$-His | pMBP-MG | (Gavagan et al. 2020) (*13*) |
| pNJ096 | SUFU | MBP-SUFU-His | pMBP-MG | This study |
| pNJ146 | SUFU_$GBD_{281-340}$ | MBP-$SUFU_{281-340}$-His | pMBP-MG | This study |
| pNJ092 | FBXO42 | MBP-FBXO42-His | pMBP-MG | This study |
| pNJ097 | UBXN2B | MBP-UBXN2B-His | pMBP-MG | This study |
| pNJ095 | DCP1B | MBP-DCP1B-His | pMBP-MG | This study |
| pNJ094 | MEA1 | MBP-MEA1-His | pMBP-MG | This study |
| pJZ102 | GST | GST-HIS | pETARA | (Gavagan et al. 2020) (*13*) |
| pNJ070 | AviTAG-MBP<br>BirA | Biotinylated MBP | pMAL-C5X | This study |

[a]All proteins are human sequences except PKA, which is the mouse sequence.

[b]pMBP-MG is a modified version of pMAL-p2X (New England Biolabs) with an N-terminal TEV-cleavable MBP tag and a C-terminal His6 tag.

[c] pMG024 was constructed by inserting GST from pETARA (*107*) and the λPPase expression cassette (without the His tag) from pMG026 into the pES001 backbone. The GSK3β_S9A mutant (pMG071) was cloned into this dual expression cassette.

**Table S3.** Plasmids for cell culture experiments, related to Methods

| Plasmid | Expressed Protein | Vector | Source |
| --- | --- | --- | --- |
| mpNJ029 | TurboID-GSK3-$Axin_{381-407}$ | ATTB | This study |
| mpNJ023 | TurboID-GSK3 | ATTB | This study |
| pES1028 | Axin-mCherry | pCDNA3.1(+) | (Gavagan et al. 2023) (*24*) |
| mpNJ101 | AxinGBD-mCherry | pCDNA3.1(+) | This study |
| pEK102 | mCherry | pCDNA3.1(+) | (Gavagan et al. 2023) (*24*) |
| mpNJ067 | FLAG-SUFU | pCDNA 3.1(+) | This study |
| mpNJ072 | FLAG-SUFU$\Delta GBD_{281-340}$ | pCDNA 3.1(+) | This study |
| mpNJ075 | SUFU_$GBD_{281-340}$-mCherry | pCDNA 3.1(+) | This study |
| pBRM1012 | Firefly Luciferase (PGK promoter) | pGL4.53 | (Walker et. al 2024) (*62*) |
| pBRM1018 | Nanoluc<br>(8x Gli promoter, Hh reporter) | pGL4.53 | (Walker et. al 2024) (*62*) |
| pBRM1112 | Nanoluc<br>(SuperTOPFlash promoter, Wnt reporter) | pTA-Luc | This study[a] |
| pEF5FRT_PKI | PKI(5-24)-mCherry | pEF5FRT | (Walker et. al 2024) (*62*) |

[a]The nanoluciferase Wnt reporter was constructed by inserting nanoluciferase in place of firefly luciferase in the SuperTOPFlash plasmid described previously (addgene #12456) (*103*).
